# MIMOSA: Bi-directional multiscale modeling toward resolving ABLIM1-dependent regulation of sarcomere force

**DOI:** 10.64898/2026.12.11.773450

**Authors:** Alec Loftus, Peter M Kekenes-Huskey

**Affiliations:** Loyola University of Chicago, Stritch School of Medicine

## Abstract

Myofilament-associated proteins, such as troponin, tropomyosin, actin, and myosin, have well-established roles in force development and contraction of the cardiac sarcomere. These proteins can rapidly tune sarcomere force on a beat-to-beat basis, frequently through post-translational modifications like phosphorylation. A less well-known myofilament-associated protein, ABLIM1, has emerged as an important modulator of cardiac force generation, through its phosphorylation-dependent tuning of length-dependent activation (LDA). A recent molecular dynamics simulation study revealed that the intrinsically-disordered region (IDR) spanning ABLIM1’s folded N- and C-termini can enable the protein to bridge adjacent thin filaments in its unphosphorylated state (SS), whereas phosphomimics (DD) or phosphorylation at sites S450 and S452 compact its IDR and thereby prevents bridging. Based on systems model simulations of myocyte contraction, the study proposed that SS ABLIM1 compromises sarcomere passive tension when it bridges thin filaments, which results in impaired LDA. In order to evaluate candidate molecular mechanisms linking ABLIM1 phosphorylation to LDA, we have developed a multiscale framework, Multiscale Iterative Mapping and Optimization for Self-consistent Module Alignment (MIMOSA), that quantitatively and self-consistently couples molecular dynamics with systems model simulations. Based on this framework, we represent trial molecular mechanisms as simulation module configurations, which are evaluated by MIMOSA to determine the modules’ experimental agreement and self-consistency. MIMOSA enforces up- and down-scaling modeling results at each scale, which expands on conventional ‘forward modeling’ that relies on upscaling estimated microscale results (i.e. molecular properties) to predict macroscale (sarcomere) responses. The bidirectional scaling is achieved by iteratively optimizing figures of merit (figure of merit (FOM)s), which we define as parameters shared between microscale- (molecular), mesoscale- (1D continuum) and macroscale (cellular) level simulation modules. A trial configuration’s optimized FOMs provide an assessment of the modeled molecular mechanism’s physical plausibility. We evaluated several configurations via MIMOSA that represented molecular mechanisms by which DD ABLIM1 could maintain normal LDA, whereas the unmodified SS ABLIM1 could impair force development. The MIMOSA results indicate that the configurations reflecting a transient, phosphorylation-dependent folding/unfolding of ABLIM1’s IDR provide the best agreement with published experimental observations. Based on these results, we offer a refined molecular mechanism by which ABLIM1 could modulate LDA: the constitutively phosphorylated ABLIM1 collapses its IDR through modest contraction and folding, while the dephosphorylated configuration bridges thin filaments, whereby it interferes with a titin z1z2 region critical for passive tension. Given this application to ABLIM1 and the framework’s generalizability, MIMOSA may provide a platform to investigate the multiscale molecular mechanisms used by myofilament associated proteins to regulate sarcomere force development.

## 2 Introduction

The cardiac sarcomere is a macromolecular machine that generates force in response to elevated cytosolic calcium (Ca^2+^), through the concerted activity of many myofilament-associated proteins [1]. According to the sliding filament theory, the fundamental mechanism of sarcomere force development begins with Ca^2+^-binding to troponin C (TnC), subsequent binding of the troponin I switch region to TnC, changes in troponin T and tropomyosin (Tm) conformations that unveil myosin binding sites on actin, and finally the formation of acto-myosin cross-bridges that generate force by the myosin ATPase. Sarcomere contraction is tightly-regulated on a beat-to-beat basis and rapidly adapts to cardiac demand. This is evident in the Frank-Starling effect, or LDAat the sarcomere level, whereby a contracting cardiac myocyte generates greater force when stretched relative to its resting slack length [2]. Much of the rapid regulation of sarcomere force, including LDA, is linked to reversible, post-translational modifications (PTMs) of these and other myofilament-associated proteins. Phosphorylation of myofilament-associated proteins is among the most well-studied types of PTMs [3, 4]. Although hundreds of phosphorylatable sites on myofilament associated proteins have been identified so far [5], of which many have been functionally characterized, the molecular mechanisms linking site-specific phosphorylation to sarcomere-level responses are not well-understood. As a recent example, ABLIM1 has emerged as a phosphorylation-dependent modulator of LDA[6], for which details of its molecular mechanism are only beginning to come into focus [7].

ABLIM1 is a highly phosphorylatable [6], ca 88 kD / 778 amino acid protein that localizes to the Z-disk bordering adjacent sarcomeres in cardiac myocytes [8]. It consists of four LIM domains within its N-terminus (97-343) and a villin headpiece (VHP)-like domain at its C-terminus (710-778), which are linked by an 368 amino acid IDR[8]. Stachowski *et al* demonstrated in mouse cardiomyocytes that knockout of Glycogen Synthase Kinase 3 Beta (GSK3B), a kinase with a nuanced role in cardiac dysfunction [9, 10], results in reduced ABLIM phosphorylation at sites S450 and S452[6]. Skinned cardiomyocytes isolated from GSK3B KO mice exhibited impaired LDA, which was evident as a loss of stretch-dependent Ca^2+^ sensitization, which is commonly expressed as ΔpCa_50_(from pCa50≡ (− log[*Ca*^2+^]). In addition, ABLIM1 knock-down was found to reduce sarcomere passive tension, the restoring force arising from titin that is strongly implicated in LDA[11, 12]. Lastly, the Stachowski *et al* study demonstrated that reconstituted (unphosphorylated), full-length ABLIM1 forms complexes with z1z2 domain titin constructs in vitro, whereas GSK3B treated ABLIM1 does not. Altogether, these experimental observations provide potential clues to the molecular mechanism linking ABLIM1 phosphorylation to sarcomere force generation.

Phosphorylation-dependent modulation of contractility is inherently a multi-scale phenomenon, originating from molecular-level physicochemical properties that influence cardiac mechanics at cellular, tissue, and whole-organ levels. At the molecular level, all-atom and coarse grained molecular dynamics (MD) are commonly used to probe molecular mechanisms of myofilament-associated protein function and their modulation by phosphorylation [13]. For instance, MD has been used in investigations of LIM domain-containing proteins, including variants of muscle LIM protein (MLP/CSRP3) associated with cardiomyopathy [14], the LIM2 domain of the protein Four And A Half LIM Domains 1 (FHL1) [15, 16], and a recent study of over forty LIM domains binding to F-actin ‘clefts’ induced by strain [17]. To our knowledge, however, only one study has applied MD to ABLIM1, which demonstrated that phosphorylation and aspartic acid (D) phosphomimics both impacted the conformation ensembles of fragments representing its LIM domain-containing and linker segments [7]. Specifically, modifications at sites S450 and S452 compacted its linker relative to the unmodified (SS) protein. More broadly, computational approaches have been extensively used for modeling protein IDRs, with many focusing on predicting their conformation ensembles to rationalize biophysical characterizations and in vivo functional behavior (reviewed in [5, 18]. Given the complexity of IDRs relative to well-folded protein domains, IDR studies rely on diverse methodologies [18], including *ab initio* structure prediction, Monte Carlo techniques, enhanced MD conformation sampling techniques like REMD, IDR-tuned forcefields like Martini FF[19] or ABSINTH[20], and conformation reweighting [5, 21].

At the sarcomere level, cardiac systems models are commonly used to simulation key steps in force generation, such as by representing Ca^2+^-dependent activation of troponin TnC or actin/myosin crossbridge formation, as ordinary differential equations [22–24], whose parameters are fit to experiment. Advanced systems models have included additional terms to better reflect the biophysical basis of force generation, such as accounting for passive tension to LDA and the spatial arrangement of thin and thick (myosin) filaments in the sarcomere lattice. [2, 23, 25, 26]. These differential equation based models have been used to predict how a perturbation at the molecular level, such as a missense mutations, post-translational modification [27], or drug-binding influence force, usually by qualitatively tuning the ODE parameters [25, 28–30]. With respect to ABLIM1, Sun *et al* conducted Matmyosim systems model simulations [24], which demonstrated that reducing a force constant, k*_p_*, governing passive tension, predicted a loss of LDA (reduced pCa50 at extended sarcomere lengths) consistent with GSK3B KO data from [6].

To provide a potential molecular mechanism for how ABLIM1 phosphorylation could impact passive tension and LDA, we assumed in Sun *et al* that ABLIM1’s C-terminal VHP anchors its IDR linker to the thin filament in the z-disk; the anchoring tethers the N-terminal LIM domains where they could interact with the titin z1z2 region on an adjacent thin filament. We then used a random walk chain polymer model to predict the probability of the tethered LIM domain segment localizing near titin z1z2, using parameters derived from the MD-generated ABLIM1 conformation ensembles. Although the polymer modeling predicted higher LIM domain/z1z2 region overlap for the SS ABLIM1, which correlated with the reduced ΔpCa_50_ inferred from the Matmyosim simulations, the molecular mechanism still lacked a quantitative basis to link the observations.

We developed Multiscale Iterative Mapping and Optimization for Self-consistent Module Alignment (MIMOSA) to investigate ABLIM1’s role in LDA. The framework provides the quantitative bridge between molecular-scale (MD), mesoscale (IDR modeling), and macro-scale (Matmyosim) simulations of candidate molecular mechanisms. A key component of this MIMOSA is its use of figures of merit, which are input and output parameters shared between directly-coupled simulation modules, as a basis for bidirectional (upscaling and downscaling) of modeling data. This enables the framework to iteratively optimize each module’s underlying parameters to maximize self-consistency of all coupled modules. Our mechanistic hypotheses are written as module configuration files that define which models and parameters are used for a given condition or hypothesis; configurations with self-consistent FOMs that best align with experimental are interpreted as the most likely biophysical mechanisms underlying the cellular phenotype. Based on the MIMOSA evaluations, we provide a refined mechanism of ABLIM1-dependent modulation of LDA.

## 3 Theory

### 3.1 Framework Overview

Multiscale cardiac models that explicitly incorporate molecular information often adopt a bottom-up strategy, whereby parameter estimates from molecular simulations, such as rate constants [31], are used to parameterize corresponding states at the systems level [32, 33]. This allows the modeler to predict whether, for instance, a molecular change at the fine scale is consistent with a cellular response at the coarse scale. A downside of this approach is that it neglects details at the coarser scale that might constrain solutions at the fine scale. This is relevant to our hypothesized mechanism behind ABLIM1’s phosphorylation-dependent regulation of LDA; that is, its impact on sarcomere passive tension [6] depends on specific conformations the protein adopts relative to the thin filament arrangement at the sarcomere level.

We introduce MIMOSA as a complementary modeling strategy that supports the bidirectional (bottom-up and top-down) sharing of parameters, which we call FOMs, between simulations.The MIMOSA workflow depicted in Fig. 2 connects modules representing microscale (atomistic and coarse-grained MD), mesoscale (polymer models of IDRs), and macroscale (systems model of sarcomere contraction) simulations. We use this workflow to evaluate self-consistency of module parameters and FOMs including root mean squared end-to-end distance (*r_rms_*) of ABLIM1 fragments from MD simulations 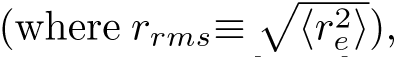 random walk chain model predictions of the LIM domain concentration, [LIM], near titin z1z2, and a passive tension force constant, k*_p_*, used for predicting force/Ca^2+^(pCa) relationships with the Matmyosim systems model. This bidirectional FOM optimization strategy not only supports forward predictions, such as relating ABLIM1’s predicted conformational ensemble properties to impacts on LDA, but also inverse predictions, such as inferring the range of *r_rms_*values compatible with an observed pCa50 measurement.

### 3.2 Framework components

#### 3.2.1 Scale-specific modules

The MIMOSA framework comprises modules defined at the microscale, mesoscale, and macroscale as a basis evaluating our mechanistic hypothesis for linking ABLIM1’s molecular properties to its impact on sarcomere force development. Each module represents a scale-specific piece of the multiscale mechanism, which maps inputs received from one modeled scale to outputs processed at another modeled scale. In this study, the microscale module maps how phosphomimics impact ABLIM1’s linker conformation ensemble, the mesoscale module relates its ensemble to the LIM domains’ proximity to the titin z1z2 region, and the macroscale module connects their proximity to impacts on passive tension and, ultimately, sarcomere force. Our MIMOSA configurations for these modules define the simulations and input data used for its predictions, including MD simulation trajectories, polymer model evaluations, and sarcomere contraction simulations we have described previously [7]. Details specific to ABLIM1 are provided in Sect. 4.1.

#### 3.2.2 Figures of merit

MIMOSA relies on FOMs shares between its modules to assess and optimize their self-consistency. We define FOMs as low-dimensional quantities (scalars, fields) that are shared between directly coupled modules. Each module estimates an FOM, Λ(*θ*) ≡ *f* (*θ*), based on its optimizable (*θ*) and intrinsic (*ϕ*) model parameters, *θ*, and a mapping *f* (*θ*). This mapping can be a closed-form expression, like a Hill model, that predicts the Λ(*θ*) based on input data, or can use numerical approaches including look-up tables or simulations. Between scales, the output from a fine scale (Λ*_i_*_−1_) is used to drive the update of (Λ*_i_*) for the coarser scale or vice versa.

#### 3.2.3 FOM optimization between modules

FOM self-consistency is evaluated MIMOSA using the loss function

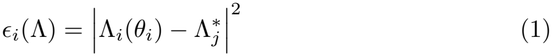

where Λ*_i_* is the FOM from module *i*, based on the state of its parameters, *θ*, and an FOM received from module *j*, to which it is coupled. Eq. 1 is used by MIMOSA to update the *i*th module’s parameters in order to minimize its FOM error. A configuration’s self-consistency is evaluated as the L2 error from all modules as 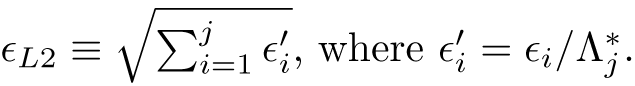

### 3.3 Algorithm

Given the FOMs and loss function we defined, MIMOSA optimizes each module’s parameters using the iterative scheme schematically represented in Fig. 2, which is detailed in Sect. S.3.1. We highlight the key steps in Alg. 1:

**Algorithm 1** Multiscale FOM Parameter Estimation Scheme

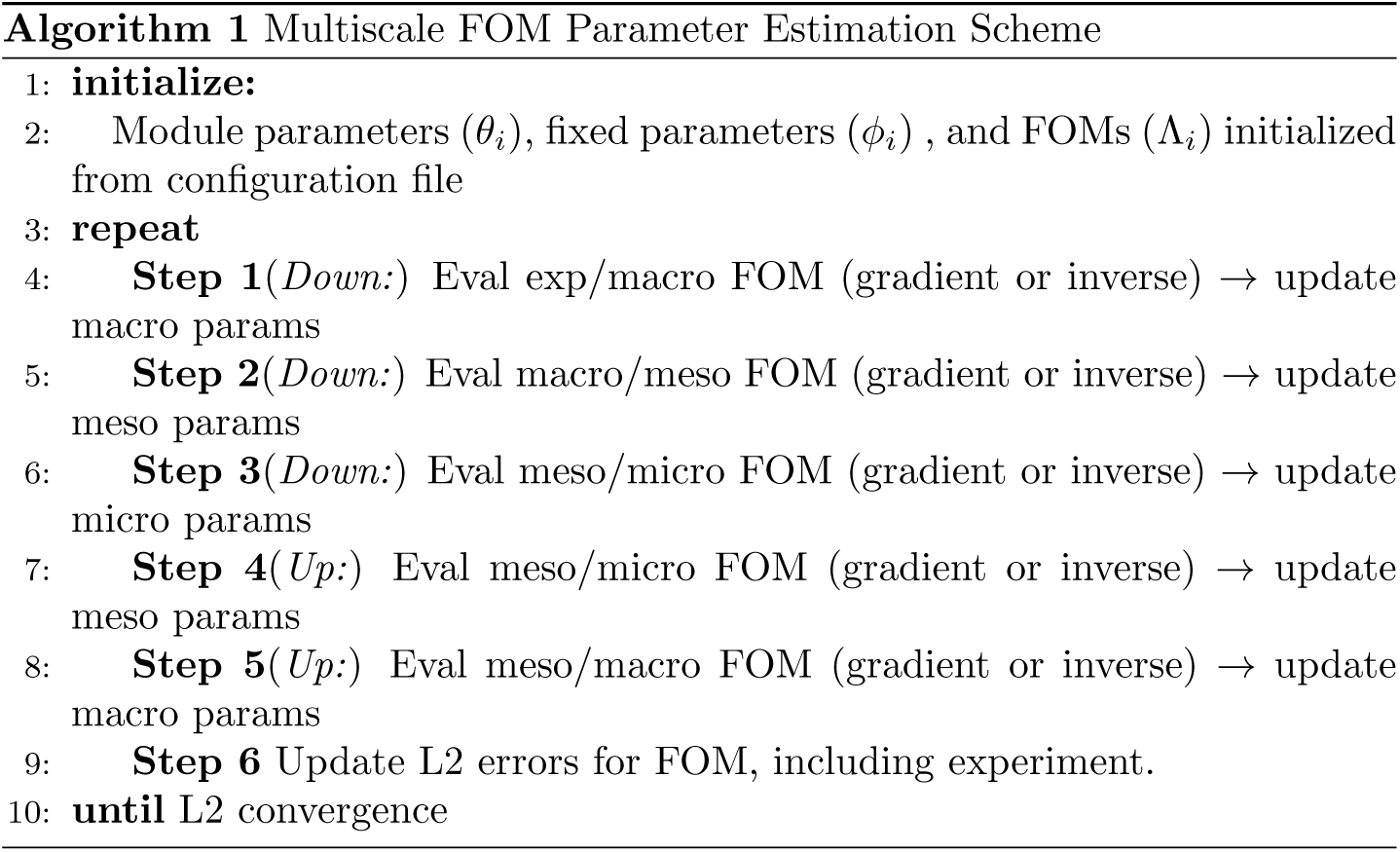

Each module’s parameters and corresponding FOM are initialized either with values or data defined in the input configuration file or by using an FOM estimate from another initialized module. Random noise is added to each FOM to vary the initial conditions. After initialization, the FOM gradient (or an inverse based on its value) is evaluated for each step in the Repeat block, which guides the update of the modules’ parameters. We illustrate this process in Alg. 2 for the downscaling operation in Step 1 of Alg. 1. This operation updates the macroscale (3) module’s parameter, xconc_macro, based on its FOM pca50_macro. In Step A, a trial value [*x*]_3_^∗^ is numerically estimated based on taking the inverse of the mapping function *pCa*50 = *f*_3_([*x*]), using Λ*_exp_*, the target pCa50 value from experiment. In Step B, a [*x*]_3*,k*_ is updated via fixed point iteration, using a dampened residual (see Sect. S.3.2). In Step C, the FOM error can be evaluated based on the updated [*x*]_3*,k*+1_ value, e.g. comparing Λ_3_([*x*]_3*,k*+1_) with Λ*_exp_*. The steps are similar for the upscaling steps in Alg. 1, except that the FOM from the finer model is directly used as a trial parameter estimate for the coarse model.

**Algorithm 2** FOM update scheme (Exp → Macro pass)

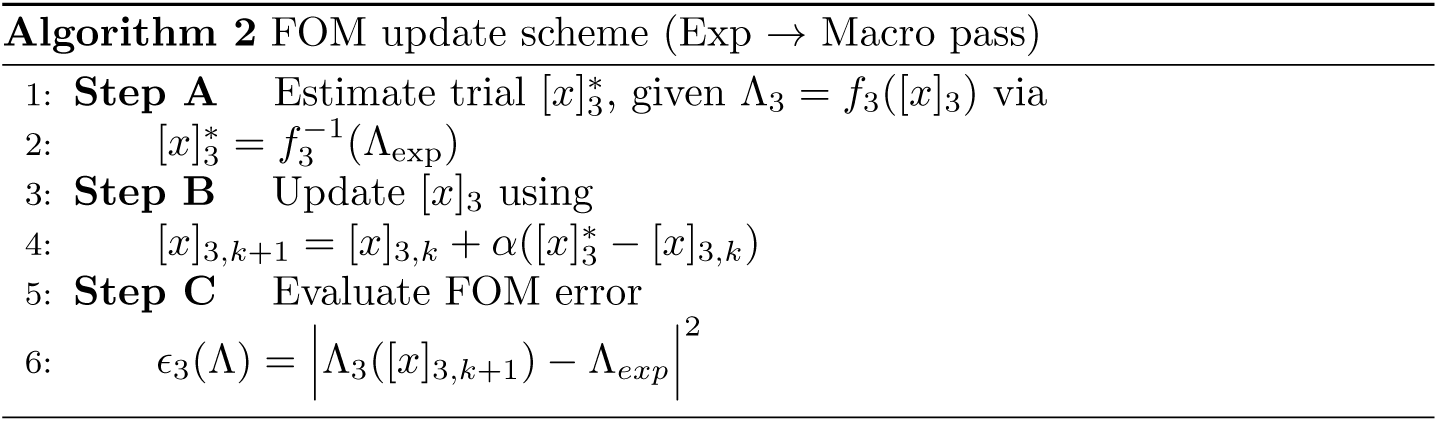

A detailed example following this optimization for the coupling between the mesoscale and macroscale is provided in Sect. S.4.1.

#### 3.3.1 Framework outcomes

The FOM errors defined in Sect. 3.2.3 provide the basis for evaluating a MIMOSA configuration’s self-consistency and plausibility of a given mechanistic hypothesis. We consider the following conditions toward this end:

- FOM convergence: if *ɛ_ij_* ≤ *λ*, the directly coupled *i*th and *j*th scales are self-consistent
- Total FOM (L2) convergence: if 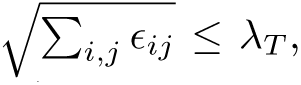 the multiscale mechanistic model is fully self-consistent (i.e. composable)

When all conditions are satisfied, the mechanistic hypothesis represented by a MIMOSA configuration is plausible, while a failure of one or more conditions could be used to reject the hypothesis. In our applications, the threshold values are not well-defined, therefore we prioritize configurations that minimize the FOM errors and have an acceptable distinguishability.

## 4 Methods

### 4.1 MIMOSA module definitions and input data

Data for this project were derived from [7] and post-processed for use with MIMOSA. Briefly, the microscale module estimates properties of conformation ensembles from published molecular dynamics simulations of ABLIM1 linker fragments, the mesoscale module relates the ensemble properties to the LIM domains’ effective concentration, and the macroscale module relates the LIM domain concentration to force based on published systems model simulations of sarcomere contraction. The simulation tools and access to generated data are detailed in [7]. The python-based MIMOSA code and its inputs are provided on Github at https://github.com/huskeypm/multimodule.

#### 4.1.1 Microscale module: (molecular dynamics simulations)

The microscale module characterizes properties of the ABLIM1 IDR fragments conformation ensembles as FOMs that are passed to the mesoscale. Key inputs, outputs, and operations include:

- Input data: csv file of ABLIM1 fragment conformations from MD simulations (described below) for the SS and DD ABLIM1 IDR fragments
- FOM: re_micro (*r_rms_*, 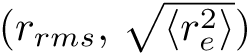) shared with the mesoscale module
- Initialization: *r_rms_*is determined from the full conformation ensemble
- Iteration: Selection of conformational ensemble subsets given input re_meso estimates from mesoscale FOM
- Output: Updated *r_rms_* based on the selected subset and passed as re_micro.

Previously, we used all-atom Molecular Dynamics (MD) and Coarse-Grained (CG) Martini simulations with Gromacs2024 [35] to sample the structural ensemble of ABLIM1’s folded and disordered domains under different phosphorylation conditions [7] consistent with GSK3B knockout [6]. These models were built using the AlphaFold structure for ABLIM1 (O14639) and the NMR structure of the ABLIM2 LIM2 domain (PDB 1V6G, unpublished structure). Phosphomimic aspartic acids were introduced using *S* → *D* mutations at putative phosphorylation sites S450 and S452 for the E343-S473 IDR fragments. Atomistic (charmm36m.ff [36]) and coarse-grained (Martini 3[19]) MD simulations were conducted using Gromacs2024 [35]. For reasons of computational expense, we used post-processed trajectories from our published SS and DD ABLIM1 MD simulations. Postprocessing consisted of estimating each frame’s *r_e_* via cpptraj [37], which were rank-ordered for a lookup-table. During the iterative Repeat block of Alg. 1), the microscale module determines the subset of fragment conformations, whose *r_rms_* best approximates the re_meso received from the mesoscale module. The subsets are based on all conformations within an interval [*r_e,min_, r_e,max_*]. The output re_micro is set to the subset’s *r_rms_*.

#### 4.1.2 Mesoscale: (Polymer theory)

The mesoscale module uses an analytic polymer model to relate the ABLIM1 fragment ensemble properties from the microscale module to the effective LIM domain concentrations used by the macroscale module. Key inputs, outputs, and steps of the mesoscale module include

- Input data: fragment lengths, *N*, and 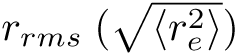 values; fitted *ν* scaling parameters
- FOM: re_meso(*r_rms_*) and xconc_meso([LIM]) shared with the microscale and macroscale models, respectively
- Initialization: Full-length *r_rms_* estimates from input re_micro; [LIM] estimates from input xconc_macro
- Iteration: Update full-length ABLIM1 *r_rms_* from input re_micro to predict [LIM]; or conversely, estimate *r_rms_* from input xconc_macro
- Outputs: Updated [LIM] passed as xconc_meso; or conversely, *r_rms_* passed as re_meso

The framework’s mesoscale module assumes the full-length, intrinsically disordered ABLIM1 linkers scale according to Eq. 2 per [38] and behave as random walk chains. MD simulation data were used for estimation of *ν* and *A*_0_ (Table S1) in [7] (described in Sect. 4.1.1) according to the scaling relationship

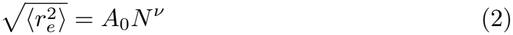

where *N* corresponds to the number of amino acids in the IDR. Eq. 2 is used to extrapolate the *r_rms_* estimate for the short ABLIM1 fragments simulated via MD to that of the full-length linker (and vice versa), using *N_short_* and *N_full_*, respectively.

The 3D end-to-end vector probability density per unit volume is given by [39]

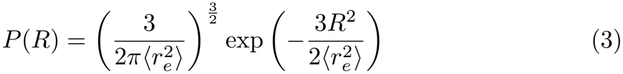

Our molecular mechanism (shown in Fig. 1) assumes that ABLIM1 is bound to the thin filament by its actin-binding VHP domain, thus the effective concentration of the tethered LIM domains near titin z1z2 on an adjacent thin filament is obtained by evaluating Eq. 3 at the actin spacing *R*. Conversion to molar units yields xconc_meso([LIM]).

**Figure 1:**
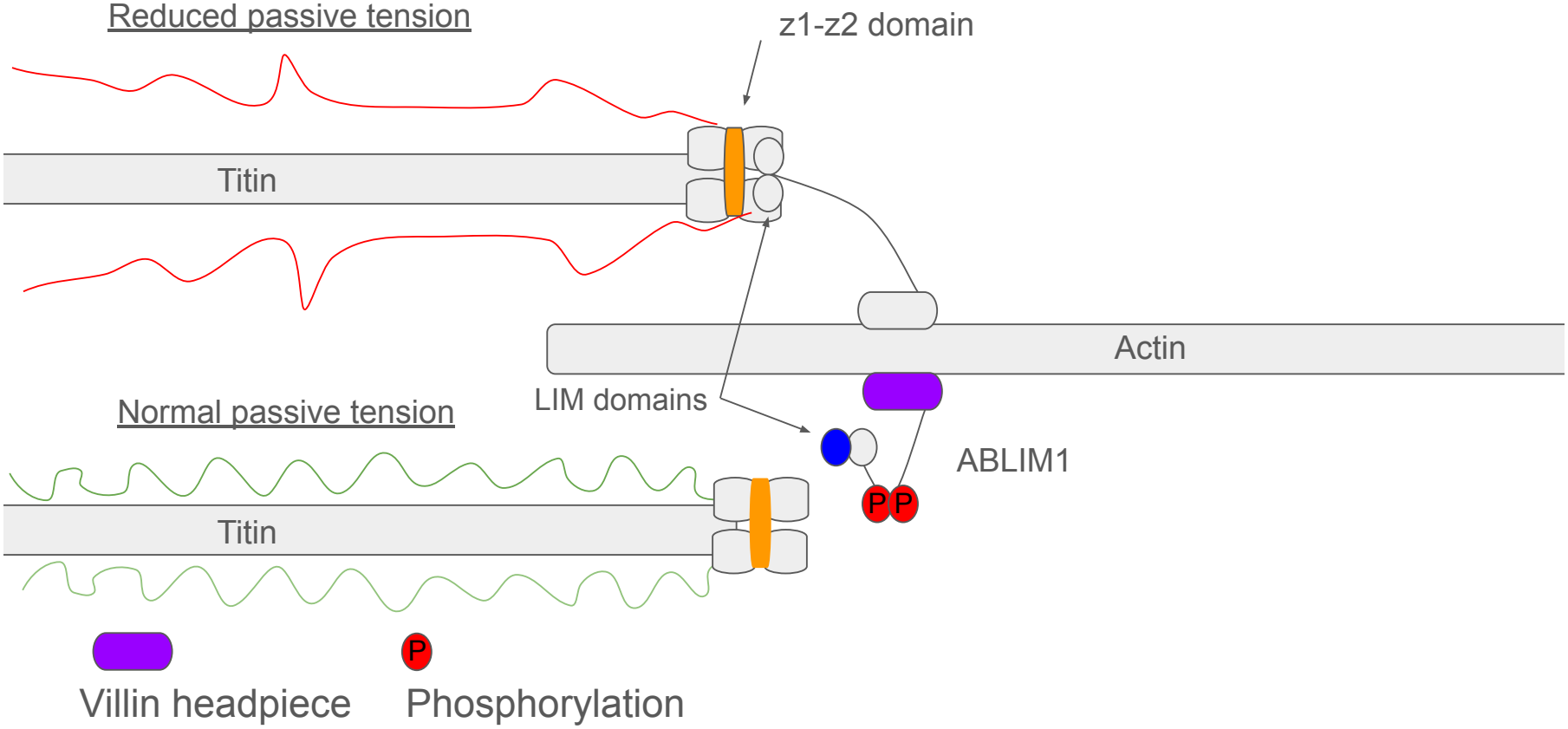
Figure 1**. ABLIM1 schematic** [7] Central hypothesis: constitutively phosphorylated, actin-bound ABLIM1 normally collapses its tethered LIM domain, restricting its LIM domains from interacting with titin; decreased GSK3B activity results in an unphosphorylated tether that permits titin/LIM interactions that disrupt sarcomere passive tension ().

**Figure 2:**
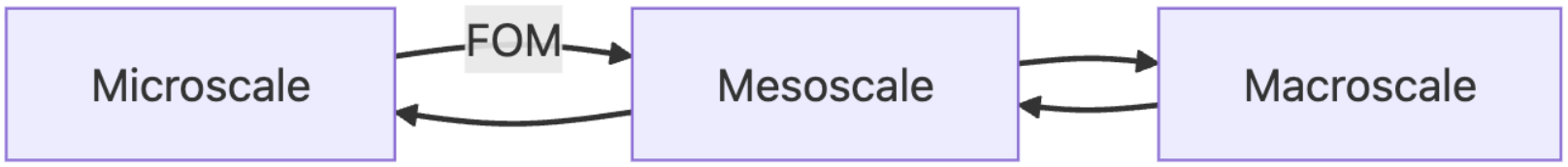
MIMOSA couples molecular dynamics simulations (microscale), analytic polymer models (mesoscale), and systems model simulations of sarcomere contraction (macroscopic) as modules that share FOMs. Each module *i* maps its optimizable parameters (*θ_i_*) and intrinsic parameters (*ϕ*) to an FOM (Λ*_i_*); Λ*_i_* and *θ_i_* are passed as inputs to the directly coupled modules *i* − 1 and *i* + 1, respectively. The framework iteratively evaluates each module as direct simulations or look-up tables in order to refine its exchanged parameters, based on inputs those coupled modules. The L2 error of all FOMs is used to assess convergence and self-consistency. FOMs in this study include root mean-squared end-to-end distance (*r_rms_*, Λ_1_), LIM domain effective concentration ([LIM], Λ_2_), and calcium sensitivity (pCa50, Λ_3_. mermaid

The mesoscale module provides upscaled and downscaled parameters during the repeat loop of Alg. 2. Python is used to numerically evaluate forward predictions of [LIM] from re_micro using Equations 2 and 3, and estimate *r_rms_* from xconc_macro.

#### 4.1.3 Macroscale: (Markov state simulations)

The macroscale module maps the mesoscale FOM ([LIM]) to sarcomere force for comparison against experiment. Its key inputs, outputs, and operations include

- Input data: csv files of force/calcium concentration (pCa) curves from systems models of contraction
- FOM: [LIM] shared with the mesoscale module; pCa50 (ΔpCa_50_) matched with experiment
- Initialization: the best-fit passive tension parameter *k_p_* (normalized as *τ*) to experiment is used to estimate [LIM]
- Iteration: Update pCa50 given xconc_meso or conversely, estimate [LIM] from pCa50
- Output: Updated [LIM] passed as xconc_macro or conversely, updated pCa50passed as pca50_macro

We also report the predicted pCa50 for a given *τ* for direct comparison with experiment, where applicable.

We used Matmyosim [34] to predict steady-state sarcomere force generation as a function of pCa50, as well as model parameters including the passive tension constant, k*_p_*. The Matmyosim engine assumes that force is a summation of active force (from myosin/actin crossbridges) and passive as the sarcomere is stretched to *L* from its resting slack length *L*_0_ per

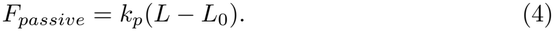

We previously rationalized [7] that localization of ABLIM1’s LIM domains to the titin z1z2 region impairs passive tension. In [7], we fitted *k_p_* in order to reproduce control and GSK3B KO data force/pCa data from [6] using Matmyosim(Table S1). Force/pCa prediction data from the Matmyosim fitting procedure, where k*_p_* was varied, were compiled as lookup tables for the macroscale module.

To link the macroscale module force predictions with upscaled [LIM] estimates from the mesoscale module, we assumed *k_p_* follows a Hill relationship dependent on the LIM domain concentration. Namely, for LIM-dependent inhibition of passive tension, we used the mapping

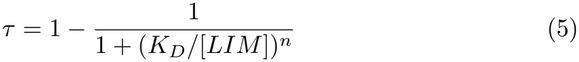

where *τ* represents the normalized passive tension k*_p_* constant from 1 (maximal *k_p_*) to 0 (minimal *k_p_*). The LIM domain affinity, K*_D_*, and cooperativity coefficient, *n*, are not known, therefore we used 1 uM based on TnI’s affinity for TnC [40] and n=2 to reflect cooperative binding, respectively (see Table S1). Because we do not obtain passive tension estimates directly from experiment, but rather through Matmyosim simulations, we draw comparisons with experiments using predicted pCa50values.

The macroscale module provides upscaled and downscaled estimates of pCa50 and [LIM], respectively. The downscaling stage queries the Matmyosim lookup table for simulations, whose predicted pCa50 values best reproduced the experimentally-observed ΔpCa_50_shifts at L=2.3 uM relative to L=1.9 uM. The passive tension parameters (*τ_macro_*) associated with the best-fit simulation is used to numerically estimate [LIM] from Eq. 5, after which it is passed to the mesoscale module as xconc_macro. Conversely, the upscaling stage uses Eq. 5 to predict *τ_macro_* given xconc_meso, which is used to look up the corresponding Matmyosim simulation, and its associated pCa50 value. Each scaling operation reports the Ca^2+^ sensitivity shift as ΔpCa_50_ for ease of comparison.

### Experimental Data

We briefly summarize the experimental data from [6] that are used in this study. Stachowski *et al* mobilized skinned cardiomyocytes from control and GSK3B KO mice slack (1.9 *µ*m) and extended (2.3 *µ*m) sarcomere lengths (SL), and recorded steady-state force/pCa curves summarized in Fig. 3b. LDA is evident as an increase in the calcium-sensitivity at extended SLs relative to slack; the authors demonstrated normal LDA in control cardiomyocytes, based on their recordings of half-maximal force at pCa50=5.93 (1.18 uM Ca^2+^) when extended, relative to pCa50=5.78 (1.66 uM Ca^2+^) at slack, yielding ΔpCa_50_=0.15. In contrast, LDA was diminished in GSK3B KO cardiomyocytes (ΔpCa_50_=0.01).

**Figure 3:**
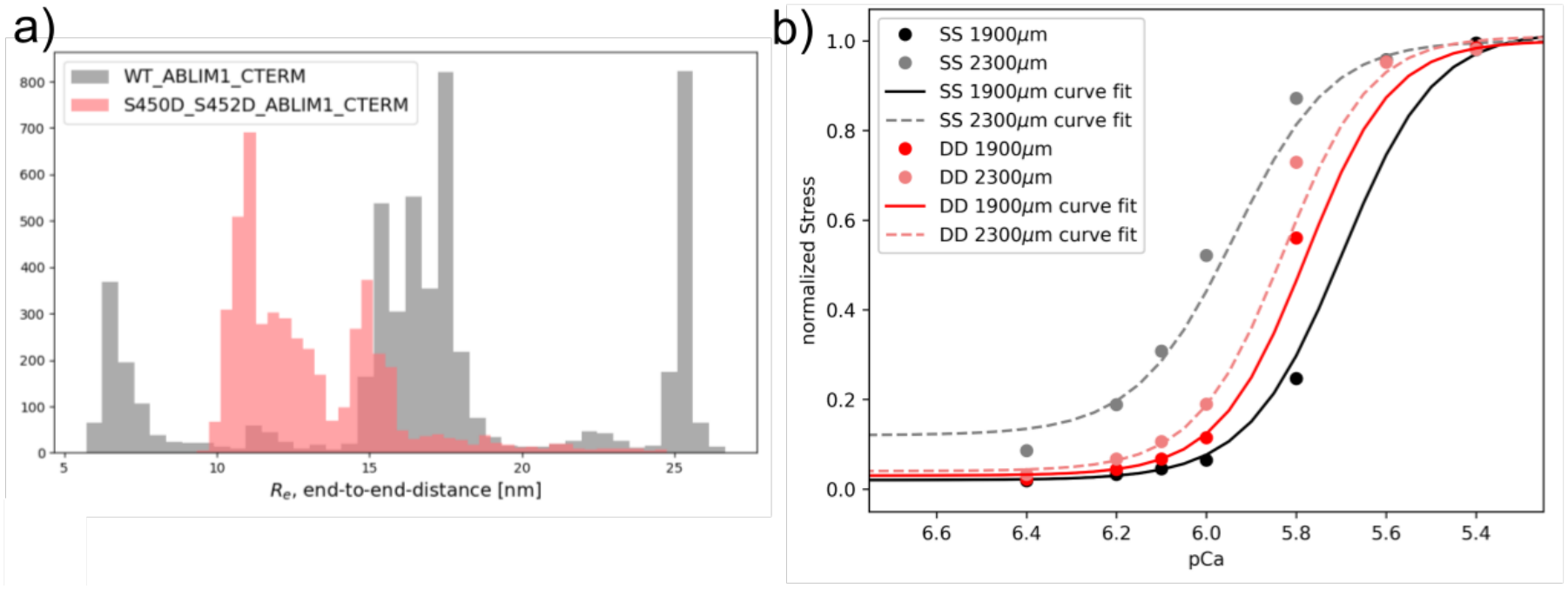
MIMOSA input data for ABLIM1 evaluations. a) *r_e_* histogram from MD/CG simulations, b) Matmyosim[34] Simulated Force vs. pCa curves [7] for slack (1900*µm*) and extended (2300*µm*) SS and DD models.

## 5 Results

We hypothesized that ABLIM1’s N-/C-terminal linker regulates its LIM domain’s interaction with the titin z1z2 region on adjacent thin filaments, whereby it impacts passive and ultimately LDA. We assume that ABLIM1 is localized to the z-disk [8], where it is anchored to the thin filament by its VHP domain [41, 42]. Phosphates or phosphomimics compacts its intrinsically-disordered linker, which prevents the LIM domains from interacting with nearby thin filaments, whereas dephosphorylation extends the linker and promotes interactions with the titin z1z2 region. To quantitatively evaluate this hypothesis, in this study we built a multiscale framework, MIMOSA, that self-consistently couples effective parameters from MD simulation data (microscale), polymer model predictions (mesoscale) and systems modeling of sarcomere contraction (macroscale). The optimized model, when provided with MD data for unphosphorylated (SS) and phosphomimic (S450D,S452D; DD) linker fragments spanning E343-S473, predicts differences in the LIM domains’ local concentration near titin’s z1z2 domain. Given that that differences in the Ca^2+^-sensitivity of force generation were evident for stretched sarcomeres, our analyses targeted extended sarcomere lengths, for which we show the SS ABLIM1 conditions yielded ΔpCa_50_ shifts consistent contractility data from Stachowski *et al* [6].

### 5.1 Input data from independent simulations

We first summarize the simulation strategies and data generated in [7] that are used by our multiscale framework. Chiefly, molecular dynamics simulations of phosphorylated and unphosphorylated ABLIM1 fragments yielded predictions of the fragments’ conformation ensembles. A systems model of sarcomere contraction provided predictions of steady-state force over physiologically-relevant calcium concentrations (pCa), where we fit parameters associated with passive tension to align with force/pCa data from Stachowski *et al*. Given the considerable computational expenses of these simulation engines, the generated data were assembled as look-up tables for the framework’s microscale and macroscale modules. For the mesoscale module that relates the MD conformation data to the LIM domain distribution, direct numerical estimation of the polymer modeling equations were done on demand within the framework’s iterative scheme (Alg. 1).

#### 5.1.1 Molecular dynamics simulations (microscale)

The microscale module input data comprised MD simulations of the 131 residue ABLIM1 fragments (E343-S473) from [7] Fig. 4. We include here a histogram of the computed *r_e_* values in Fig. 3A and root-mean-square end-to-end distance (*r_rms_*) values in Table 1. These simulations predicted that the DD ABLIM1 fragments were more compact than those of the unphosphorylated (SS) comparison data.

**Figure 4:**
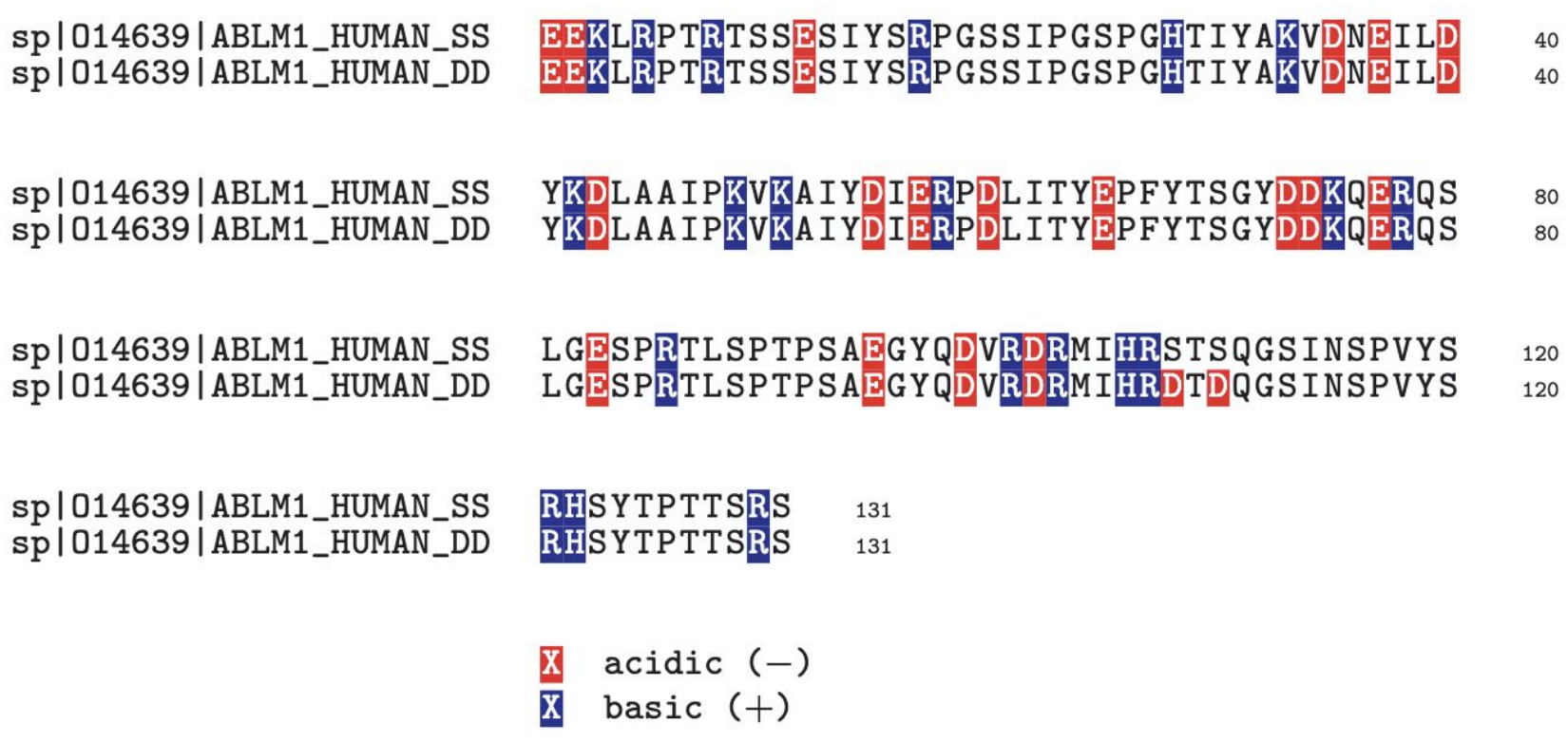
Alignment of WT and phosphomimic ABLIM1 sequences, colored by residue charge.

**Table 1:** Module parameters FOMs from independent module runs. Parameter values are determined using the simulation data from Sun *et al*. *τ_macro_*(tau_macro) is a free parameter based on the passive tension constant fitted to control data in [6] (k*_p_*=118 N m^−2^ nm^−1^) The native (S450,S452) ABLIM1 is designated as SS, whereas the phosphomimic (S450D,S452D), is indicated as DD.

| Scale | Symbol | Param | Value (DD) | Value (SS) |
|---|---|---|---|---|
| microscale (N=131) | *r<sub>rms</sub>* [nm] | RE_MICRO | 13.3 | 17.9 |
| mesoscale (N=368) | *r<sub>rms</sub>* [nm] | RE_MESO | 26.1 | 36.0 |
| macroscale | *τ<sub>macro</sub>* | TAU_MACRO | 1.0 | 0.12 |
| macroscale | ΔpCa<sub>50</sub> | PCA50_MACRO | 0.20 | 0.09 |
| Experiment | ΔpCa<sub>50</sub> | PCA50_EXP | 0.15 | 0.01 |

#### 5.1.2 Polymer modeling (mesoscale)

The mesoscale module relates ensemble properties from MD simulations of the 131 amino acid ABLIM1 linker fragments to their full-length equivalents (368 aa), in order to assess the potential for interactions between the LIM domains and the z1z2 region. The extrapolated *r_rms_* values were 26.1 and 36.0 nm for the DD and SS cases, respectively, by using Eq. 2 with the previously determined scaling parameter fits of *ν* = 0.65 and *ν* = 0.68 (see Table 1).

#### 5.1.3 Sarcomere simulations (macroscale)

The macroscale module input data uses Matmyosim force/pCa predictions as a function of k*_p_*. Best fits reported in [7] were obtained using k*_p_*= 118 N m^−2^ nm^−1^ for DD (yielding *τ_macro_*≡ k*_p_*/kpmax = 1.0) and k*_p_*= 14 for SS (*τ_macro_*= 0.12), which yielded ΔpCa_50_ predictions of 0.20 and 0.09 (see Fig. 3b). In addition, we extended this published dataset with simulations that varied the k*_off_* parameter, which governs the dissociation of Ca^2+^ from troponin C. These data are provided as lookup tables for the macroscale module.

### 5.2 Framework results

#### 5.2.1 Application to SS ABLIM1

We first tested whether the SS ABLIM1 data from the independent MD and Matmyosim simulations yield self-consistent FOMs and low L2 error, as conditions for a composable and physically-consistent molecular mechanism.

The base configuration uses the output data from the independent simulation data and subjects module FOMs to 100 refinement iterations. During the Initialize stage (Sect. 3.3), the microscale and mesoscale modules yielded FOM estimates of and re_micro= 17.9 nm for xconc_meso=4.14 µM, respectively. Independently, the macroscale module is initialized by querying the Matmyosim lookup table for simulations with predicted pCa50s that are best aligned to the experimental reference pca50_exp. This target value of 5.82 for the extended sarcomere length was defined to be nearly identical to the fitted Matmyosim pCa50 prediction at slack length (pCa50=5.81). Matmyosim simulations with pCa50=5.822 were selected from the macroscale module lookup table, which were based on runs with a normalized passive tension constant of *τ_macro_*=0.08. Numerical inversion of Eq. 5 given tau_macro yielded [LIM]=3.32 uM.

After initialization, the Repeat block of Alg. 1 optimizes module parameters to best enforce self-consistency. This stage first down-scales FOMs from the macroscale down to the microscale module. Accordingly, in Step 1 pca50_macro was advanced toward the target pca50_expby a dampened fixed point iteration Eq. S3, after which the refined FOM was used to estimate xconc_macro. In Step 2, the xconc_macrowas used to update xconc_meso, after which inversion of Eq. 5 yielded re_meso. The Flory equation rescaled the re_meso estimate for the full-length ABLIM1 IDR linker to the IDR fragment data managed by the microscale module. The final downscaling operation occurs in Step 3, during which the re_micro is advanced using the rescaled re_meso, which in turn was used to query the ABLIM1 conformation lookup table for subsets with the closest ensemble *r_rms_*.

Upscaling from the microscale module begins with setting re_micro to the *r_rms_* of best-fit ensemble subset. In Steps 4-6, xconc_meso was updated based on re_micro, and subsequently, the refined xconc_meso was used to query the best-fit pca50_macro. FOM errors were assessed at each upscaling stage for the L2. Steps 1-6 were repeated until convergence of the Ł2 error, which entailed roughly 40 iterations for the base SS ABLIM1 configuration (Fig. 5).

**Figure 5:**
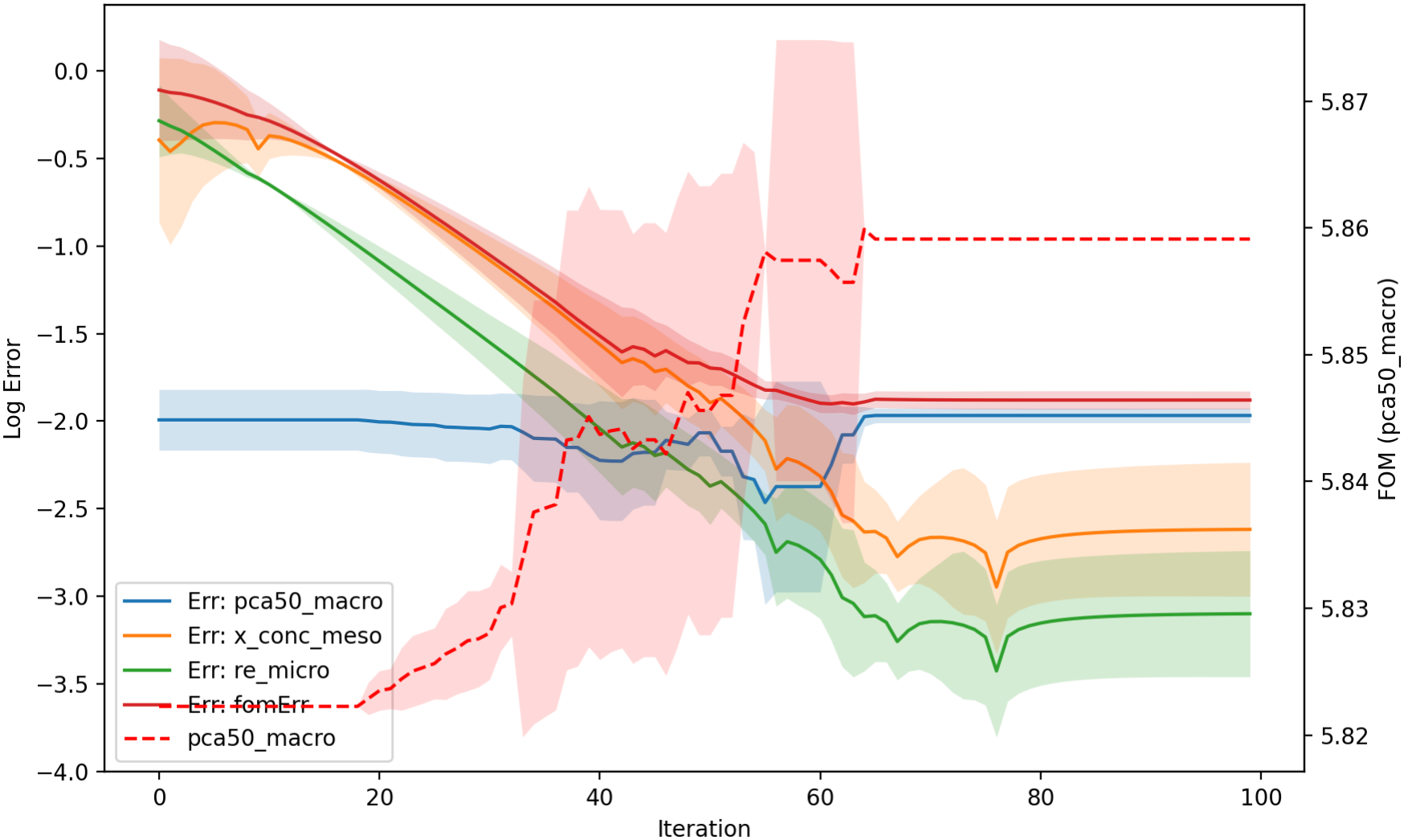
Error convergence for individual FOMs and L2 error. Convergence behavior of the 10th to 90th percentile of data across 20 replicates of the unphosphorylated ABLIM1 reference case (base), including re_micro (green), xconc_meso (orange), pca50_macro(blue), and the L2 FOM error (red). The converged value of pca50_macro(dashed red) is reported in Table 2. md_flory_myosim_nophospho_cooperative.json

The converged FOMs for the base SS ABLIM1 configuration were determined to be re_micro=11 nm, xconc_meso=3.3 uM, tau_macro=0.08, ΔpCa_50_=0.01, with an Ł2 FOM error of ≈0.001 (see Table 2). Relative to the independent simulations summarized in Table 1, the MIMOSA optimization process produced a more compact subset of MD-predicted ABLIM1 conformations, a lower [LIM] (xconc_meso) adjacent to the titin z1z2 region, a comparable passive tension constant tau_macro. To assess the independent simulation data’s self-consistency, we performed a single optimization iteration and compared the modestly-refined FOMs (noopt) to those of the base configuration. The minimal refinement performed for the noopt configuration yielded re_micro≈ 17 nm, xconc_meso ≈ 4.3 uM, and produced ΔpCa_50_and L2 estimates of -0.04 and 1.1, respectively. Although both the optimized (base) and unoptimized configurations produced small L2 errors (≲ 1) and close alignment with pca50_exp, which are our criteria for a physically reasonable, e.g. ‘composable’, molecular mechanism, MIMOSA optimization clearly improved FOM self-consistency across scales as evidenced by its much smaller L2 error (≲ 1e-2).

To evaluate the sensitivity of passive tension (tau_macro) estimates to the module FOMs, we performed a rudimentary sensitivity analysis based on intermediate FOMs values sampled during MIMOSA’s optimization procedure. At each iteration, the framework modules provide updated FOMs (Λ(*θ*)), whose derivatives (*∂*Λ*_i_/∂θ_i_*) reflect a given FOMs sensitivity to a parameter *θ*. In Fig. 6, we plot the macroscale module xconc_macro values relative to the re_micro estimates from the microscale module, based on twenty replicates with randomly-initialized module states. Each replicate is drawn as a connected trajectory of point estimates that starts at an open circle (initial state) and ends at a red star (final state). Across all trials, these data highlight a nonmonotonic dependency of the LIM domain effective concentration on the microscale conformation ensemble *r_rms_*, which suggests there is a critical intermediate range of conformation lengths that optimize overlap with the titin z1z2 region. In Fig. 6a) the local sensitivity *∂*Λ*_i_/∂θ_j_* differs along each trajectory, and replicates that begin at widely dispersed xconc_macro values (≈1.5–5 *µ*M) near re_micro ≈ 17 nm follow distinct routes, highlighting the dependence of the sensitivity estimates on a configuration’s initial conditions. Nevertheless, most replicates converge to a compact region near re_micro ≈ 10.4 nm and xconc_macro ≈ 2.7 *µ*M.

**Figure 6:**
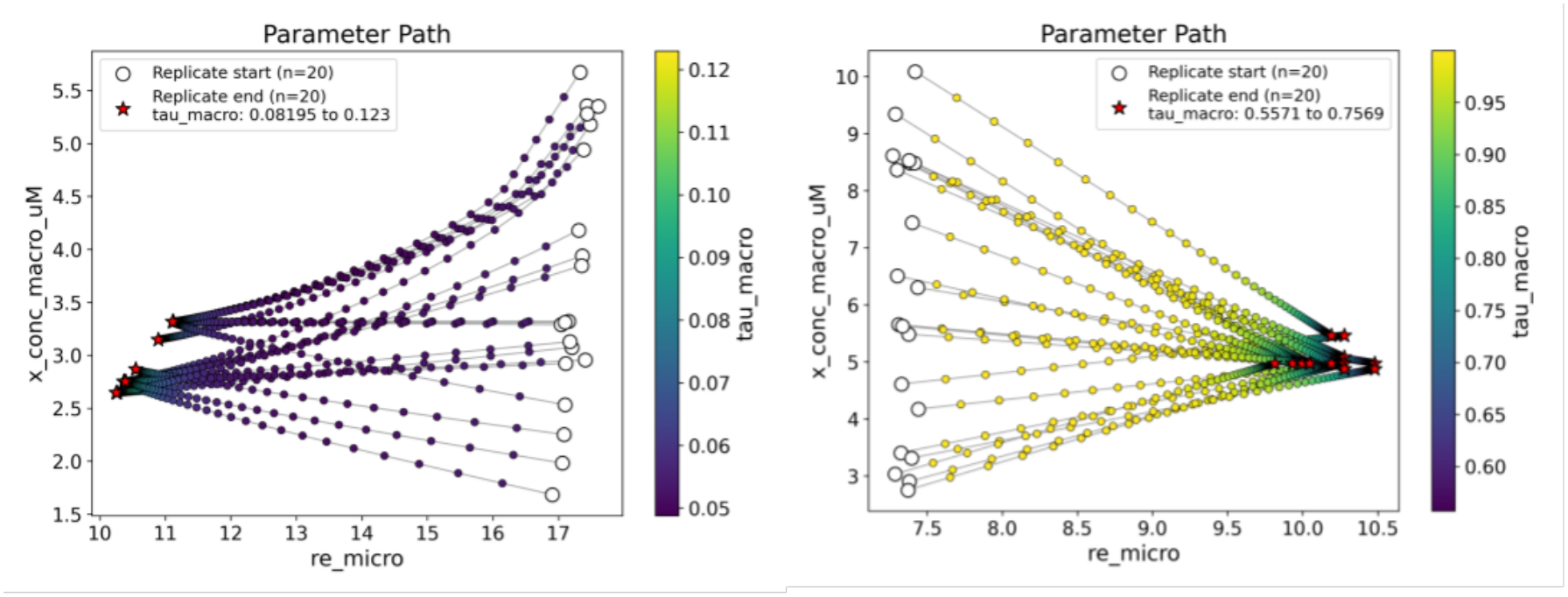
Sensitivity analysis of xconc_macro vs re_micro for SS ABLIM1. a) (base) re_micro was estimated from the MD-predicted unphosphorylated ABLIM1 343-473 fragments conformations. *xconc_macro_* reflects the LIM concentration predicted at the macroscale, based on *τ_macro_*= 0.08. The framework’s best-fit predictions for *τ*, *τ_pred_*, are indicated in the color bar. tau_macro=0.08 corresponds to the normalized *k_p_* based on our Matmyosim fits to the Stachowski *et al* GSK3B-KO force/pCa data. b) (lt100).Only conformations with *r_e_ <* 10 nm were used for this example to demonstrate the framework’s inability to identify model parameters that establish agreement with experiment. plot_landscape.py used to generate

**Table 2:** SS ABLIM1. Converged FOM estimates and L2 error for the unphosphorylated ABLIM (SS) condition. base corresponds to the default conditions, while others are alternative configurations.

| Case | *r*<sub>*e*,micro</sub>[*nm*] | *x*<sub>*conc*,meso</sub> [uM] | *τ*<sub>macro</sub> | ΔpCa50(macro) | *ϵ*<sub>Δ*pCa*</sub> | *ϵ*<sub>*L*2</sub> |
|---|---|---|---|---|---|---|
| *independent/noopt* (SS) | 17 ± 0.070 | 4.3 ± 0.013 | 0.052 ± 3.0 × 10<sup>−4</sup> | -0.038 ± 0.00 | 1.5 × 10<sup>−3</sup> ± 1.5 × 10<sup>−3</sup> | 1.1 ± 0.17 |
| BASE | 11 ± 1.9 × 10<sup>−3</sup> | 3.3 ± 2.2 × 10<sup>−3</sup> | 0.08 ± 9.9 × 10<sup>−5</sup> | 0.012 ± 1.6 × 10<sup>−4</sup> | 3.1 × 10<sup>−3</sup> ± 1.4 × 10<sup>−3</sup> | 9.4 × 10<sup>−3</sup> ± 4.3 × 10<sup>−4</sup> |
| COMPACT | 10 ± 3.3 × 10<sup>−7</sup> | 2.6 ± 2.9 × 10<sup>−7</sup> | 0.58 ± 0.055 | -0.023 ± 1.8 × 10<sup>−6</sup> | 0.021 ± 3.8 × 10<sup>−3</sup> | 0.76 ± 0.041 |
| EXTENDED | 18 ± 0.081 | 4.1 ± 0.018 | 0.35 ± 2.0 × 10<sup>−3</sup> | -0.023 ± 8.3 × 10<sup>−7</sup> | 6.2 × 10<sup>−3</sup> ± 6.7 × 10<sup>−3</sup> | 0.54 ± 0.013 |
| NOCOOP | 15 ± 1.8 × 10<sup>−3</sup> | 4.5 ± 1.7 × 10<sup>−6</sup> | 0.18 ± 5.6 × 10<sup>−8</sup> | -0.023 ± 1.6 × 10<sup>−6</sup> | 0.012 ± 0.011 | 0.45 ± 0.084 |
| SPLICE VAR'T | 17 ± 1.5 × 10<sup>−4</sup> | 4.5 ± 5.6 × 10<sup>−9</sup> | 0.16 ± 6.7 × 10<sup>−10</sup> | -0.023 ± 0.00 | 7.2 × 10<sup>−3</sup> ± 7.9 × 10<sup>−3</sup> | 0.082 ± 0.013 |
| FAST-KOFF | 10 ± 9.4 × 10<sup>−3</sup> | 2.5 ± 2.0 × 10<sup>−3</sup> | 0.50 ± 9.6 × 10<sup>−5</sup> | -0.065 ± 8.9 × 10<sup>−5</sup> | 9.1 × 10<sup>−6</sup> ± 1.5 × 10<sup>−5</sup> | 9.1 × 10<sup>−3</sup> ± 4.5 × 10<sup>−4</sup> |

We additionally shaded each data point by its associated tau_macrovalue predicted by the macroscale module. The shading illustrates the convergence of tau_macro along each trajectory toward ≈0.12, consistent with base configuration data in Table 2. Moreover, the intermediate tau_macro values support inferences of the ABLIM1 linker ensemble properties needed for a specific degree of passive tension inhibition. in Fig. 6. The latter point is further illustrated in our sensitivity analyses of a compact configuration comprising fragment conformations with *r_e_<* 10 nm. In Fig. 6b), these replicates start from shorter ensemble *r_rms_* (re_micro ≈ 7.3–7.5 nm) that converge toward subsets with higher *r_rms_* values and roughly xconc_macro=5 uM. Importantly, the intermediate tau_macro values suggest that more compact linker ensembles relieve inhibition of passive tension, which will become relevant later when we discuss DD ABLIM1.

Although ABLIM1 was shown to bind z1z2 in vitro [6], an affinity for this putative complex has not been reported. We therefore investigated the dependence of the MIMOSA’s FOM estimates on K*_D_* by performing a series of evaluations over a range of K*_D_* values bracketing our initial assumption of 1 uM. All simulations were optimized toward the same tau_macro and target pca50_exp, thus we focused on how the optimal [LIM] varied with respect to K*_D_*. In Fig. 7)a) we plot the converged xconc_macro values as a function of K*_D_* after 15 (circles) and 100 (triangles) optimization iterations. Unsurprisingly, the shorter optimization runs yielded greater variations of the final xconc_macro values, thus underscoring the importance of choosing appropriate numbers of optimization steps. In addition, these data confirm the intuitive result that weaker binding between the ABLIM1 LIM domains and the z1z2 region, as implied by larger K*_D_* values, requires higher LIM domain concentrations to maintain consistent extents of passive tension inhibition.Because xconc_meso and re_micro are interdependent in our framework model, we observed roughly proportional changes in optimized re_micro values relative to the input K*_D_* constants. Importantly, since the *r_rms_*values of the MD-generated fragment conformation ensemble subsets converge toward a maximum of 15 nm, the corresponding xconc_meso predictions are constrained below ≈ 4.5 uM. Because of these physical constraints, we found that the L2 error increases for K*_D_* values above 1 uM, leading to physically-inconsistent model parameters.

**Figure 7:**
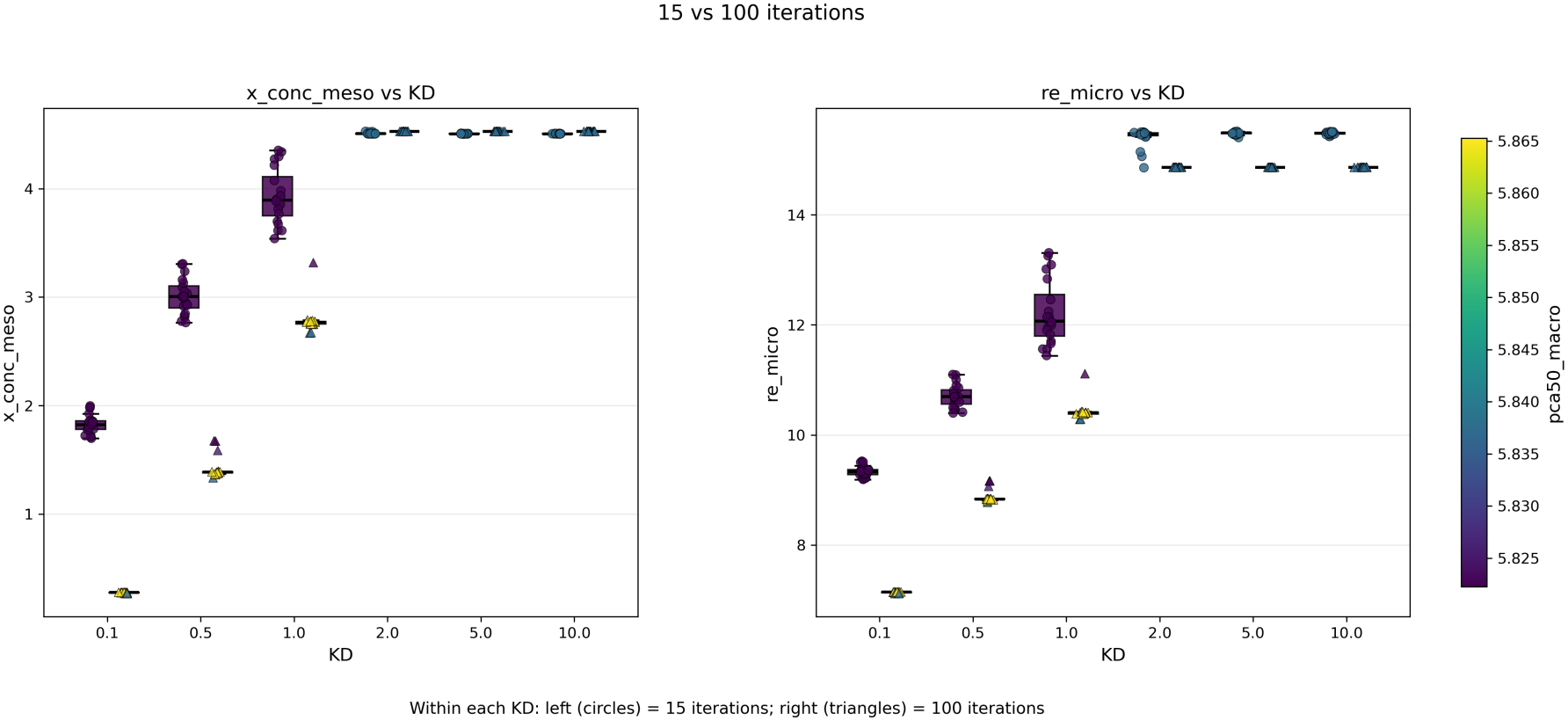
**Boxplots of FOM response to varying KD in selective tau range for 15 vs 100 iterations**. The KD parameter of md_flory_myosim_nophospho_cooperative.json was modified to vary from 0.1 to 10.0 and 20 replicates of each KD value were run. The final iteration’s x_conc_meso and re_micro were recorded and the boxplots are displayed here, with 15 iterations on the left and 100 iterations on the right for each KD shown. (See Table 4). Files used: run_kd_iteration_sweep.py plot_kd_boxplots_iterations.py

We next evaluated several alternative molecular mechanisms underlying SS ABLIM1’s apparent impact on ΔpCa_50_. This is afforded through the modular architecture of MIMOSA, which enabled us to accommodate variations of model formulations, input data, and input parameters. First, the compact configuration introduced with our sensitivity analyses provide a test of whether a compact ensemble of SS ABLIM1 fragments is sufficient to inhibit passive tension and maintain ΔpCa_50_ values consistent with experiment. This is tested by defining the MD fragment subset to use for the alternative configuration (compact in Table 2), then assessing the configuration’s converged FOMs by their L2 error and agreement with experiment. For this example, tau_macro converged to 0.58, which lead to a modest Ca^2+^ sensitization (ΔpCa_50_=-0.023) in conflict with experiment. Conceptually, the compact ensemble members are too short to meaningfully interact with neighboring thin filaments, yielding incorrect ΔpCa_50_ predictions and a significant *L*2 that reduce the plausibility of the alternative molecular mechanism.

Although ABLIM1’s regulation of LDA by controlling passive tension is the core mechanism investigated in this study, we investigated the alternative hypothesis that the dephosphorylated protein instead alters Ca^2+^dissociation from Troponin C (TnC). To investigate this mechanism, we performed a series of Matmyosim simulations that maintained constant passive tension and varied the dissociation rate constant k*_off_*. Similar to our formulation for k*_p_*, we assumed that the k*_off_* value is dependent on the tethered LIM domain concentration at the thin filament (see Sect. S.3.3). The corresponding fast_koff yielded convergent FOMs and agreement with the target tau_macro as k*_off_* approached 100 [1/s]. The increased k*_off_* reflects Ca^2+^’s reduced affinity for TnC, which shifts the force/pCa profile for extended sarcomeres toward lower pCa values (higher Ca^2+^ concentrations) However, the weaker k*_off_* has a comparable impact on the force/pCa50 profile at the slack length (data not shown). This effect would lead to a normal, stretch-dependent ΔpCa_50_, in conflict with Stachowski *et al*’s observations for GSK3B KO mice [6].

In Table 2, we report MIMOSA results for several other module configurations, including an example using an extended conformation ensemble (extended) based on ABLIM1 fragment conformations with *r_e_* exceeding 15 nm, a splice variant (isoform v) from the NCBI gene database [43] with a linker length of N=311 (splice var’t), and a non-cooperative inhibition model that uses n=1 for Eq. 5 (non-cooperative). These alternative configurations yielded L2 errors that exceeded those from base, suggesting that latter describes the most plausible multiscale mechanism.

#### 5.2.2 Application to DD ABLIM1

We next tested whether the molecular mechanism implicated in SS ABLIM1’s disruption of passive tension could explain the normal ΔpCa_50_ under control conditions, using our data for DD ABLIM1. This configuration used the MD-generated DD ABLIM1 fragment conformation ensemble (*r_rms_*=13.0), the Flory scaling parameter (*ν* = 0.65) and a target pca50_exp of 5.96. This target value reflects a 0.15 pCa unit shift from the predicted pCa50 at slack length. Converged FOMs *r_rms_*=9.5 nm, [LIM]=1.7 uM, and ΔpCa_50_=0.21 (Table 3). Despite the reasonable agreement with the experimentally-observed ΔpCa_50_, the L2 error was significantly higher than that which was reported for the base SS ABLIM1 configuration. The discrepancy manifested in small *τ_macro_*values indicative of substantially reduced passive tension. The basis for this reduction stemmed from the xconc_mesovalues that were modestly lower than those predicted for SS ABLIM1. In other words, the compaction of the IDR fragments evident from the MD simulations did not appreciably limit LIM domain overlap with adjacent z1z2 regions.

**Table 3:** Predicted FOMs for unphosphorylated (SS base), phosphorylated (DD_base) and folded phosphorylated (DD DD_wfold) ABLIM1 configurations. The folded form (DD_wfold) accounts for binding of the LIM domains to the linker’s S450D/S452D motif. *ɛ_pCa_* corresponds to the relative error between target and converged pCa50, while *ε* is the L2 error.

| Case | *r*<sub>*e*,micro</sub>[*nm*] | *x*<sub>*conc*,meso</sub> [uM] | *τ*<sub>macro</sub> | ΔpCa50(macro) | *ϵ*<sub>Δ*pCa*</sub> | *ϵ*<sub>*L*2</sub> |
|---|---|---|---|---|---|---|
| SS BASE | 11 ± 1.9 × 10<sup>-3</sup> | 3.3 ± 2.2 × 10<sup>-3</sup> | 0.08 ± 9.9 × 10<sup>-5</sup> | 0.012 ± 1.6 × 10<sup>-4</sup> | 3.1 × 10<sup>-3</sup> ± 1.4 × 10<sup>-3</sup> | 9.4 × 10<sup>-3</sup> ± 4.3 × 10<sup>-4</sup> |
| DD_BASE | 9.5 ± 0.17 | 1.7 ± 0.15 | 0.26 ± 0.033 | 0.21 ± 2.9 × 10<sup>-7</sup> | 0.013 ± 9.0 × 10<sup>-3</sup> | 12 ± 1.1 |
| DD_FOLD | 9.5 ± 0.19 | 0.37 ± 0.067 | 0.88 ± 0.039 | 0.21 ± 5.7 × 10<sup>-7</sup> | 0.015 ± 8.7 × 10<sup>-3</sup> | 1.8 ± 0.52 |

**Table 4:** Additional configurations following descriptions detailed in Sect. S.3.3. *ɛ_pCa_* corresponds to the relative error between target and converged pCa50, while *ε* is the L2 error.

| Condition | ΔpCa<sub>50</sub>(SS) | ΔpCa<sub>50</sub>(DD) | *ϵ<sub>pCa</sub>*(SS) | *ϵ<sub>pCa</sub>*(DD) | \|*ε*\| Error (SS) | \|*ε*\| Error (DD) |
|---|---|---|---|---|---|---|
| AVIDITY | 0.027 ± 1.5 × 10<sup>-6</sup> | 0.21 ± 2.1 × 10<sup>-6</sup> | 6.7 × 10<sup>-3</sup> ± 8.7 × 10<sup>-3</sup> | 9.9 × 10<sup>-3</sup> ± 5.1 × 10<sup>-3</sup> | 0.012 ± 5.6 × 10<sup>-3</sup> | 0.92 ± 4.8 × 10<sup>-5</sup> |
| NOCOOP | -0.023 ± 1.6 × 10<sup>-6</sup> | - | 0.012 ± 0.011 | - | 0.45 ± 0.084 | - |
| BASE | 0.012 ± 1.6 × 10<sup>-4</sup> | 0.21 ± 2.9 × 10<sup>-7</sup> | 3.1 × 10<sup>-3</sup> ± 1.4 × 10<sup>-3</sup> | 0.013 ± 9.0 × 10<sup>-3</sup> | 9.4 × 10<sup>-3</sup> ± 4.3 × 10<sup>-4</sup> | 12 ± 1.1 |
| BASE_FOLD | - | 0.21 ± 5.7 × 10<sup>-7</sup> | - | 0.015 ± 8.7 × 10<sup>-3</sup> | - | 1.8 ± 0.52 |
| EXTENDED | -0.023 ± 8.3 × 10<sup>-7</sup> | - | 6.2 × 10<sup>-3</sup> ± 6.7 × 10<sup>-3</sup> | - | 0.54 ± 0.013 | - |
| FAST-KOFF | -0.065 ± 8.9 × 10<sup>-5</sup> | - | 9.1 × 10<sup>-6</sup> ± 1.5 × 10<sup>-5</sup> | - | 9.1 × 10<sup>-3</sup> ± 4.5 × 10<sup>-4</sup> | - |
| COMPACT | -0.023 ± 1.8 × 10<sup>-6</sup> | - | 0.021 ± 3.8 × 10<sup>-3</sup> | - | 0.76 ± 0.041 | - |
| PEXT | 0.027 ± 1.2 × 10<sup>-6</sup> | 0.21 ± 1.7 × 10<sup>-6</sup> | 8.8 × 10<sup>-3</sup> ± 4.0 × 10<sup>-3</sup> | 0.016 ± 0.011 | 0.22 ± 0.081 | 0.29 ± 0.12 |

#### 5.2.3 pABLIM Folding as a refined hypothesis

We therefore refined our candidate mechanism by which DD ABLIM1 maintains normal passive tension, in part by leveraging our sensitivity analyses. The data in Fig. 6b indicated that the fragment conformation ensemble subsets used with the compact configuration exhibited *r_rms_* values below 10 nm, which negatively correlated with tau_macro. Furthermore, as the ensemble sizes approached a minimum of 7 nm, their associated *τ_macro_* values approached 1, which represents normal (uninhibited) passive tension. Hence, it was evident that shortening of the full-length DD ABLIM1 beyond the contraction induced by the phosphomimics linker may sufficiently reduce the LIM domains’ effective concentration near titin z1z2. In light of which, we hypothesized that a significant degree of shortening could arise if DD ABLIM1 were able to form transient, intramolecular interactions. Such intramolecular phosphorylation-dependent interactions have been observed in proteins with IDRs (reviewed in [44]) and coincidentally in GSK3B[45].

Weak IDR/LIM domain association could in principle be afforded through electrostatic interactions that are modulated by the presence of charged phosphates or phosphomimics; in fact, ABLIM1’s LIM domains are enriched in positively charged amino acids and include two divalent Zn atoms per domain (Fig. S1), which could give rise to a nonspecific, electropositive field. In complement, the phosphorylatable S450 S452 residues are situated in a motif with a local positive charge density (see Table S2) that could be repelled by the cationic LIM domains. Upon phosphorylation or the introduction of phosphomimic substitutions, the sequence could shift toward a negative charge density that might facilitate attractive, non-specific electrostatic interactions with the LIM domains. To investigate how such an intramolecular interaction induced by phosphorylation might influence passive tension, we assumed that association of the LIM domains near sites S450-S452 could fold upon phosphorylation, which would reduce its effective length by 107 residues if the LIM domains associate near sites S450-S452. Under this assumption, the corresponding DD_wfold configuration predicted *τ_macro_* values approaching 0.88 and L2 errors approaching 1.8. Hence, by considering secondary interactions induced by phosphorylation, we obtain a more plausible mechanistic model to explain ABLIM1’s regulation of passive tension.

### Additional alternative configurations

We lastly considered additional alternative hypotheses that were represented by alternative module formations and MIMOSA configurations (see Sect. S.3.3 for modeling descriptions.) These included an additional conformation subset for the microscale module (gt150), a ‘buried’ LIM domain for the mesoscale model (pexthill), and different Hill models for the macroscale modules (hillavidity,nocoop). gt150 was based on using SS ABLIM1 conformations with *r_e_* values greater than 15 nm that we expected to ‘overshoot’ the adjacent thin filament and thereby diminish its inhibition of passive tension. Trials with these configurations led to higher L2 errors than the base configuration. The ‘buried’ configuration (pexthill) represented abrogated LIM domain interactions with the z1z2 region upon phosphorylation at S216, which resides between the LIM2 and LIM3 domains. Lastly, we adapted our inhibitory Hill model to reflect LIM domain binding avidity, e.g. the sequential binding of individual LIM domains to the z1z2 region. The first bound LIM domain localizes and thereby enhances the binding of a second LIM domain, which together provides an enhancement of the apparent binding affinity relative to isolated (unlinked) LIM domains. These alternative configurations yielded L2 error estimates that were somewhat improved relative to those we reported for the base SS ABLIM1 and DD ABLIM1 base-fold configurations. Although, many parameters introduced for these alternative configurations were unknown, the ability to quickly evaluate competing descriptions is helpful in determining viable candidates for further characterization.

## 6 Discussion

### 6.1 Refined mechanism of ABLIM1-mediated impacts on passive tension

Loss of GSK3B activity is associated with site-specific reductions in ABLIM1 phosphorylation and impaired LDA[6]. In this study, we introduced MIMOSA, a self-consistent, multiscale workflow, to quantitatively evaluate a molecular mechanism linking ABLIM1 phosphorylation to LDA, using a simulation approach and data introduced by Sun *et al* [7]. Based on our findings, we propose a refined mechanistic model for GSK3B-dependent regulation of LDA via ABLIM1 phosphorylation: under control conditions, ABLIM1’s LIM/VHP linker adopts a compact conformation stabilized by interactions between its tethered LIM domains and the motif containing pS450 and pS452; this compact state prevents the ABLIM1 LIM domains from overlapping with the titin z1z2 region in adjacent thin filaments, which supports normal LDA by preserving sarcomere passive tension. When GSK3B activity is reduced, decreased phosphorylation at sites S450/S452 leads to extension of the linker, which positions its tethered LIM domains near titin’s z1z2 region, where it disrupts passive tension and ultimately LDA.

As with any simulation approach, the reliability of the MIMOSA predictions depend on the plausibility of its underlying assumptions. While the MIMOSA modules yielded predictions that were quantitatively consistent with experimental observations, several model assumptions should be validated. The first of which is that ABLIM1 is anchored to actin within the cardiac sarcomere Z-disk by its VHP. Though villin is known to bind actin [42] and ABLIM1 has been shown to localize to the cardiac z-disk [8] in mice, it is not yet clear if ABLIM1 is anchored by its VHP. Relatedly, our MIMOSA results suggest that the ABLIM1 linker *r_rms_* needs an extensive length change to meaningfully impact our predictions of the LIM domain concentration, and consequently, passive tension. MD data from Sun *et al* suggests that phosphomimics support linker compaction relative to SS ABLIM1, further compaction is needed to adequately decrease [LIM]-we suggest that ABLIM1 folding onto itself when phosphorylated would satisfy this requirement. In future studies, protein-protein docking simulation studies using the LIM domain and IDR linker fragments may identify stable poses, though such studies are nontrivial for Intrinsically disordered proteinss [18]. Alternatively, in vitro characterization of reconstituted ABLIM1 constructs may offer a more direct path forward, such as via small-angle scattering techniques for radii of gyration [7, 18] or co-immunoprecipitation assays [6].

Although Stachowski *et al* [6] demonstrated that full-length ABLIM1 binds titin z1z2 constructs in vitro, it has not yet been established if the interaction is mediated by the LIM domains and if the interaction occurs in vivo. Telethonin is an integral component of capping proteins on thin filaments [46], where it tightly coassembles [47] with two flanking z1z2 domains titin molecules [48]. Based on a structure of the telethonin/z1z2 complex, [7] *et al* performed protein-protein docking of the ABLIM1 LIM domains with an isolated z1z2 segment. The predicted poses were found to remain intact following short molecular dynamics simulations, and yielded thermodynamically-favorable binding free energies using the MM/GBSA end-point method[49], which together support direct LIM-mediated binding to titin. Intriguingly, telethonin contains a region targeted by another LIM-domain containing protein, the muscle LIM protein (MLP,) that is distinct from its titin-binding sequence [50], which demonstrates that LIM domains can be incorporated near the telethonin/z1z2 complex. Nonetheless, although telethonin and MLP variants are linked to cardiomyopathy [46, 50, 51], knock out studies suggest that sarcomeres deficient in telethonin [51] or MLP [50] primarily impacted stress sensing.Ultimately, determining the exact molecular mechanism by which ABLIM1 modulates contractility will require more refined structural and functional characterizations of the actin binding proteins of the z-disk.

### 6.2 MIMOSA evaluation of ABLIM1-dependent mechanisms?

#### 6.2.1 Innovation in Multiscale framework

We developed MIMOSA to quantitatively evaluate a mechanistic hypotheses bridging local physicochemical changes (phosphorylation) to allosteric impacts on IDR conformations and sarcomere force generation. MIMOSA optimization of FOMs shared between its simulation modules enables us to constrain parameters at each scale, while providing quantitative information to help excluded nonphysical mechanisms and hypotheses that did not satisfactorily align with experimental observations. We validated the MIMOSA for ABLIM1 by assessing the FOMerrors and agreement with experimental contractility data for several alternative module configurations, in order to identify the most likely mechanisms. Although MIMOSA was developed for a specific application to ABLIM1, we anticipate it can be adapted to other myofilament proteins or systems models that rely on molecular parameters, given its modular architecture that supports the integration of additional physical models, simulation engines, and data.

#### 6.2.2 Prior art

MIMOSA adds to the extensive history of multiscale modeling approaches that have played a central role in computational investigations of sarcomere function Among these, methods for translating cell- or tissue-level contraction to organ-level cardiac output have matured considerably[13] since the advent of the Huxley model circa 1957 [52], including recent efforts that accommodate patient-specific structural and functional data [28, 53]. These methods tend to use parsimonious systems models at the cellular level, which predict stresses that are upscaled to continuum tissue and heart models [23, 54]. Conversely, downscaled tissue-level information can include strain and electrical potentials for driving cell models [23, 55].

Methods coupling molecular-level information derived from myofilament proteins with models of meso- or macroscale (cellular) response are less prevalent in comparison. Recent efforts in this area have focused on components of the troponin complex [31], tropomyosin [56], and myosin [29, 33]. In contrast to whole-heart modeling, where parameter scaling is bidirectional, molecular-scale multiscale methods tend to upscale molecular-level quantities, which could include protein-protein association rates or binding affinities [56], to coarser scales, without complementary downscaling. In our study of ABLIM, we found that the bidirectional optimization quickly converged and provided sufficient detail to rule in and rule out competing mechanistic hypotheses.

#### 6.2.3 Sensitivity analysis

The MIMOSA optimization strategy yielded intermediate data points that enabled basic investigation of the model FOMs to their underlying parameters. Sensitivity analyses of this form can be especially useful for models that have large parameter sets and significant input data uncertainty, as well as to isolate parameters that disproportionally impact model performance to guide follow-up experimental or modeling studies. We found that the MIMOSA modules tended to converge to similar end-point values for FOMs, despite randomizing their initial values, which likely reflects constraints imposed by our limited MD and Matmyosim data. Even with the limited sensitivity analysis data, we found it sufficient for investigating how our assumed LIM domain/z1z2 region affinity (K*_D_*) influenced the degree to which passive tension was inhibited, and an inverse problem of estimating linker lengths that preserved normal passive tension. The latter findings enabled us to implicate folding of the ABLIM1 IDR as a potential regulatory mechanism.

#### 6.2.4 Evaluation of Alternative models wioth MIMOSA

The adaptability of MIMOSA to facilitated quantitative evaluation of alternative mechanistic models, such as the avidity (avidity) configuration [57] (see Sect. 5.2.3). Although we found that the alternative model formulations had significant impacts on their predicted ΔpCa_50_ relative to default configurations, their performance is limited to the accuracy of their underlying parameters. For instance, we did not have validated information for the avidity configuration, such as the orientation of potential LIM binding sites on z1z2 or properties of the linker segment spanning the LIM. Thus critical evaluation of the alternative models will necessitate follow-up parameterization studies to definitively determine the most likely molecular mechanisms.

### 6.3 Independent modeling approaches underlying MIMOSA

Although the core principle of MIMOSA is to provide a platform for linking computational models at the molecular through cellular scales, we discuss in brief the simulation techniques we used in this study.

#### 6.3.1 Molecular Modeling of Sarcomere Proteins

Molecular modeling and molecular dynamics simulations have long been applied to prominent myofilament proteins including the troponins, the thin filament, alpha-actinin, myosin, and MYBPC [31, 33, 58–63] among others. Frequently, the goal of MD simulations is to predict how molecular changes due to substrate binding, post-translational modifications, or mutations impact a modeled protein’s structure and function. Historically, simulations studies have focused on myofilament proteins that are well-folded domains and thus amenable to all-atom, explicit solvent MD simulations. Since ABLIM1 contains extensive IDRs[64], we opted for a coarse-grained approach to characterize its conformation ensemble. The Martini 3 force field (FF) is a compromise between the accuracy of an all-atom force field and the ability to support longer simulation ns more extensive conformation sampling. Martini has been routinely applied to intrinsically disordered proteins with hundreds of amino acids [65, 66], which motivated our focus on fragments of ABLIM1’s IDR, instead of the full-length protein. The predicted ABLIM1 ensembles with the Martini forcefield appeared to be reasonable based on our fitting of the Flory scaling parameter (*ν*) [38, 67], and moreover, the observed IDR compaction with phosphomimics is consistent with established charge-dependent impacts on IDR conformations [68, 69]. The charges of the WT and phosphomimics can be found in Fig. 4). Nonetheless, because Martini FF does not capture structural changes that arise from atomistic-scale interactions, such as the formation of secondary structure, there could be other structural changes that influence ABLIM1’s conformation ensemble. Follow-up simulations with conventional all-atom MD and self-consistency checks ([70]), or alternative modeling strategies such as ABSINTH-based [20] Monte Carlo and replica-exchange MD [18, 71], could be valuable in this regard.

#### 6.3.2 mesoscale polymer modeling

Two key assumptions in our characterization of the ABLIM1 IDR linker was that its ensemble size abides a Flory scaling relationship and that the segment behaves as a random walk chain polymer. Given that the Flory scaling relationships has been shown to be a reasonable model for other Intrinsically disordered proteinss or IDR-containing proteins [67], we anticipated that it would be suitable for extrapolating trends from the ABLIM1 fragment MD data to the full-length linker. Nonetheless, experiments will be necessary to validate the *ν* scaling parameters fits we obtained based on the ABLIM1 fragment simulations, and to confirm their validity for full-length linker. We also assumed that the ABLIM1 disordered linker behaved as an random walk chain polymer following [72]. This assumption afforded us an analytic probability distribution of its end-to-end distance dependent on a single parameter, *r_rms_*, though Intrinsically disordered proteinss tend to exhibit self-avoiding behavior that can expand their size [67]. That said, as molecular simulations and ab initio structure prediction, such as IDR ensemble predictors like IDPConfomerGenerator[73] continue to improve, explicit solvent, all-atom simulations of ABLIM1 ensembles may become tractable and alleviate somewhat the dependence on polymer modeling for extrapolating fragment data. Nonetheless, polymer models still offer strong advantages in deriving physical parameters from first principles or translating predicted properties different solvent conditions [67].

Prominent limitations of the random walk chain model assumed for the mesoscale module include the assumptions that the all segments within the chain are identical and are self-avoiding. Sequence-dependent differences in amino acid side chains, such as the side chain sizes, hydrophobicity, and charges are all expected to limit the validity of the first assumption, especially if localized folding or unfolding events are induced by phosphorylation. In addition, the z-disk is enriched in myofilament proteins, inclusive of intact thin filaments, actinin, MLP, and calsarcin [74, 75], which could reduce the accessible free volume [76] and thereby increase the likelihood of intrachain interactions. These considerations can significantly influence the scaling behavior of the ABLIM1 IDR and its interaction with targets.

#### 6.3.3 Macroscale

At the other end of the multiscale simulation spectrum, systems models of contraction have been used extensively since Huxley’s first phenomenological model of force development [52]. and variations with biophysical consideration [77–80]. Excellent reviews of these methods and relationships with whole heart modeling include [28, 81]. The biophysics-based systems models tend to share similar descriptions of force development arising from the concerted activity of the Ca^2+^-activated troponins, tropomyosin, actin, myosin, [2, 23, 25, 54], as well as other prominent myofilament proteins such as titin and MyBPC [29] Such models have provided reliable predictions of diverse contractile properties, including the steady-state force measurements used for this study, in addition to dynamic properties, like twitch dynamics.

We chose the Matmyosim model of sarcomere contraction as a compromise between minimal state-based models and spatially-explicit simulations. This choice enabled robust parameter fitting, sampling and optimization with MIMOSA, and its pairing with a phenomenological Hill model to link LIM domain binding to impaired passive tension in the absence of an established molecular mechanism. Despite its simplicity, Matmyosim explicitly models contributions of sarcomere passive tension to LDA, which were shown to be impacted by ABLIM1 phosphorylation [6]. Several other models with alternative formulations of these contributions are available including spatially-explicit models that account for the dynamic changes in the sarcomere during contraction [25, 26, 82]. Here, MIMOSA’s modular architecture could support integration of these alternative systems models, when provided appropriate FOMs to interface with its microscale and mesoscale modules.

### 6.4 Limitations

The integrative foundation of MIMOSA brings additional uncertainties and limitations beyond those described above for the individual modules. A key assumption is that the microscale, mesoscale, and macroscale modules are sufficiently complete to describe ABLIM1’s regulation of LDA. While it is straightforward to add complexity to any module, such using more complete thin filament structures [83], all-atom MD simulations of full-length ABLIM1, and spatially-detailed contractility models [26, 82], the computational expense of those simulations and numbers of fitted parameters can quickly become intractable. That said, careful selection of data that can constrain these models could significantly enhance our understanding of ABLIM1’s functional roles in the z-disk. In particular, continued refinement of the cardiac z-disk could reveal if and where ABLIM1’s folded domains localize, similar to recent cryo-electron microscopy-determined structures of the thin filament that have resolved actin-bound segments of myosin binding protein C [84]. Similarly, an improved functional understanding of how the constituent proteins of the z-disk sense, and modulate, force development could better establish ABLIM1’s specific contribution to LDA.

An additional limitation of our approach is the use of scalar FOMs that must be defined by the user. The risk of relying on the user to define those FOMs is that they may not be the most appropriate shared feature between coupled models. Although the *r_e_*, [LIM], and ΔpCa_50_FOMs chosen for this study were intuitive based on the mechanism we proposed, there are likely other suitable FOMs that could be considered. For instance, the high-dimensional space sampled in the MD simulations could identify other degrees of freedom (DOFs) important to the proposed mechanism, such as the positions and orientations of the LIM domains relative to the IDR. Principal component analysis and linear discriminant analysis form the basis of many variations of automated methods for DOF determination from MD simulations [85], and could be applied to ABLIM1 to supplement user-defined metrics. In the likely event that multidimensional FOMs provide better coupling between MIMOSA modules, extending its protocol to include standard conjugate gradient techniques or genetic algorithms will be necessary. Relatedly, the current MIMOSA implementation provides limited uncertainty quantification based on using executing multiple runs for each configuration. These estimates could be improved using Bayesian or maximum likelihood techniques.

### 6.5 Future directions

#### 6.5.1 Generalizability to other conditions for ABLIM1

Our study applies MIMOSA to probe ABLIM1 regulation of steady-state force, but extension to dynamic conditions may be feasible. For instance, a time-dependent formulations could account for the compression of the thin filament lattice at the z-disk as the sarcomere is stretched, or the kinetics of ABLIM1 association with binding targets. Separation of timescales for processes occurring at the molecular- versus sarcomere levels will be a likely condition for models using MIMOSA’s modular framework.

In addition, although studies characterizing ABLIM1’s roles in cardiac contractility are limited, there are abundant genomic and proteomic data could be amenable to the MIMOSA approach. The Clinvar database [86] lists over 100 missense mutations for ABLIM1, of which nearly all are of unknown significance, over 30 splice variants are reported in SpliceVarDB [87], in addition to dozens of phosphorylation sites in the Phosphositeplus database [88]. The sheer number of variations precludes detailed experimental characterization, which provides an opportunity for multiscale methods like MIMOSA to screen hits from these databases.

#### 6.5.2 Generalizability to other myofilament-associated proteins with intrinsic disorder (MAPID)

It is likely that the mechanism by which ABLIM1 regulates sarcomere contraction is shared by other myofilament proteins with significant intrinsic disorder. We recently used PONDR-VLXT [89] to characterize intrinsic disorder in dozens of proteins associated with the myofilament [5]. The majority of those proteins were predicted to have abundant IDRs, we coined as myofilament-associated proteins with intrinsic disorder. Prominent examples include troponin I with its disordered N- and C-terminal domains, myosin binding protein C and the myosin regulatory light chain, which both have disordered N-termini, and LIM domain-containing proteins like ZASP. Among these, both TnI and MyBPC are anchored to the thin filament and feature tethered domains (switch domain and N-terminal C domains, respectively) that are important to these protein’s functions, in remarkable similarity to ABLIM1. Given this resemblance, MIMOSA could be amenable to investigations of their molecular mechanisms.

## 7 Conclusions

We developed a multiscale computational framework MIMOSAto characterize the mechanism of ABLIM1’s phospho-dependent control of sarcomere contraction. MIMOSA features bidirectional scaling of shared parameters (FOMs) that couple simulations and physical models at microscale, mesoscale and macroscale levels. By simultaneously upscaling and downscaling these FOMs, the framework enforces self-consistency between the modeled scales, which we used to assess the physical plausibility of a given molecular mechanism. Based on the MIMOSA predictions, we propose that ABLIM1’s regulatory mechanism entails a phosphorylation-dependent compaction and possibly folding of a intrinsically disordered linker region that spans its N-terminal LIM domains and C-terminal villin headpiece. The compact IDR prevents its LIM domains from interacting with titin z1z2 within the cardiac z-disk, where it would otherwise disrupt native interactions important for sarcomere passive tension and LDA. Given that other myofilament proteins feature tethered domains with established sarcomere binding targets, we anticipate that MIMOSA’s modular framework can be adapted to other multiscale molecular mechanisms that regulate contraction.

## 8 Acknowledgements

Research reported in this publication was supported by the Maximizing Investigators’ Research Award (MIRA) (R35) from the National Institute of General Medical Sciences (NIGMS) of the National Institutes of Health (NIH) under grant number GM148284. Large language models (Gemini), MSWord and VSCode, were used for refining spelling, grammar and organization for clarity. Final document was reviewed and verified by the authors for accuracy.

## Supporting information

Full Supplement

## S Supplement

### S.1 Tables

**Table S1:**
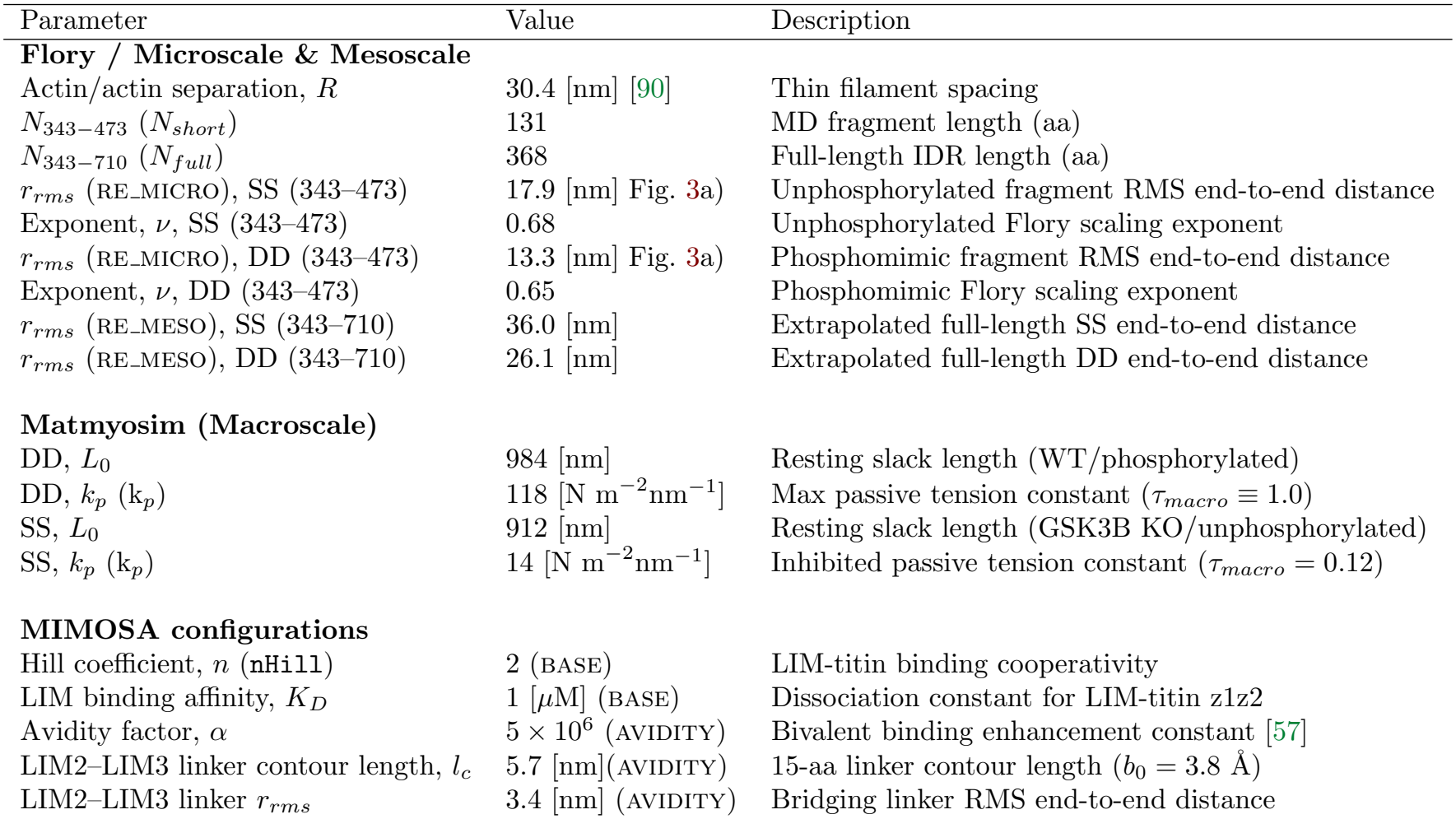
Representative model and experimental parameters. Flory parameters are used with Eq. 2, while the **Matmyosim** parameters are used as described in Methods. Parameters are derived from Sun et al [7] unless otherwise cited. Other model parameters are included with input configuration files provided with the code distribution.

| Parameter | Value | Description |
|---|---|---|
| **Flory / Microscale & Mesoscale** |  |  |
| Actin/actin separation, *R* | 30.4 [nm] [90] | Thin filament spacing |
| *N*<sub>343−473</sub> (*N*<sub>*short*</sub>) | 131 | MD fragment length (aa) |
| *N*<sub>343−710</sub> (*N*<sub>*full*</sub>) | 368 | Full-length IDR length (aa) |
| *r*<sub>*rms*</sub> (RE_MICRO), SS (343–473) | 17.9 [nm] Fig. 3a) | Unphosphorylated fragment RMS end-to-end distance |
| Exponent, *ν*, SS (343–473) | 0.68 | Unphosphorylated Flory scaling exponent |
| *r*<sub>*rms*</sub> (RE_MICRO), DD (343–473) | 13.3 [nm] Fig. 3a) | Phosphomimic fragment RMS end-to-end distance |
| Exponent, *ν*, DD (343–473) | 0.65 | Phosphomimic Flory scaling exponent |
| *r*<sub>*rms*</sub> (RE_MESO), SS (343–710) | 36.0 [nm] | Extrapolated full-length SS end-to-end distance |
| *r*<sub>*rms*</sub> (RE_MESO), DD (343–710) | 26.1 [nm] | Extrapolated full-length DD end-to-end distance |
| **Matmyosim (Macroscale)** |  |  |
| DD, *L*<sub>0</sub> | 984 [nm] | Resting slack length (WT/phosphorylated) |
| DD, *k*<sub>*p*</sub> (k<sub>*p*</sub>) | 118 [N m<sup>−2</sup>nm<sup>−1</sup>] | Max passive tension constant (*τ*<sub>*macro*</sub> ≡ 1.0) |
| SS, *L*<sub>0</sub> | 912 [nm] | Resting slack length (GSK3B KO/unphosphorylated) |
| SS, *k*<sub>*p*</sub> (k<sub>*p*</sub>) | 14 [N m<sup>−2</sup>nm<sup>−1</sup>] | Inhibited passive tension constant (*τ*<sub>*macro*</sub> = 0.12) |
| **MIMOSA configurations** |  |  |
| Hill coefficient, *n* (nHill) | 2 (BASE) | LIM-titin binding cooperativity |
| LIM binding affinity, *K*<sub>*D*</sub> | 1 [*μ*M] (BASE) | Dissociation constant for LIM-titin z1z2 |
| Avidity factor, *α* | 5 × 10<sup>6</sup> (AVIDITY) | Bivalent binding enhancement constant [57] |
| LIM2–LIM3 linker contour length, *l*<sub>*c*</sub> | 5.7 [nm](AVIDITY) | 15-aa linker contour length (*b*<sub>0</sub> = 3.8 Å) |
| LIM2–LIM3 linker *r*<sub>*rms*</sub> | 3.4 [nm] (AVIDITY) | Bridging linker RMS end-to-end distance |

**Table S2:**
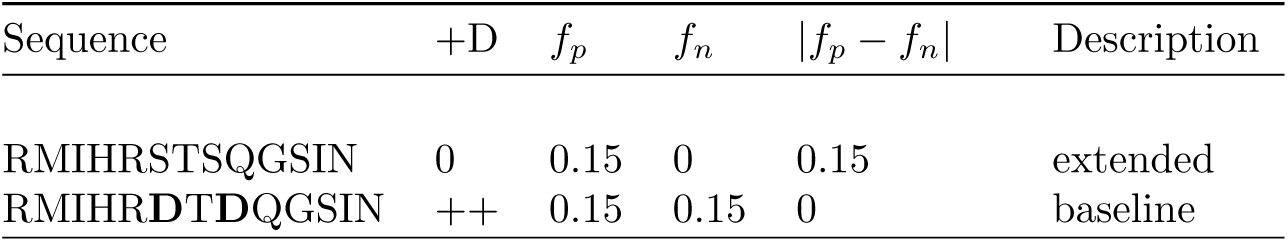
R445-N457 Sequence within LIM4-villin linker. Partial charges on fragments from [7].

### S.2 Figures

**Figure S1:**
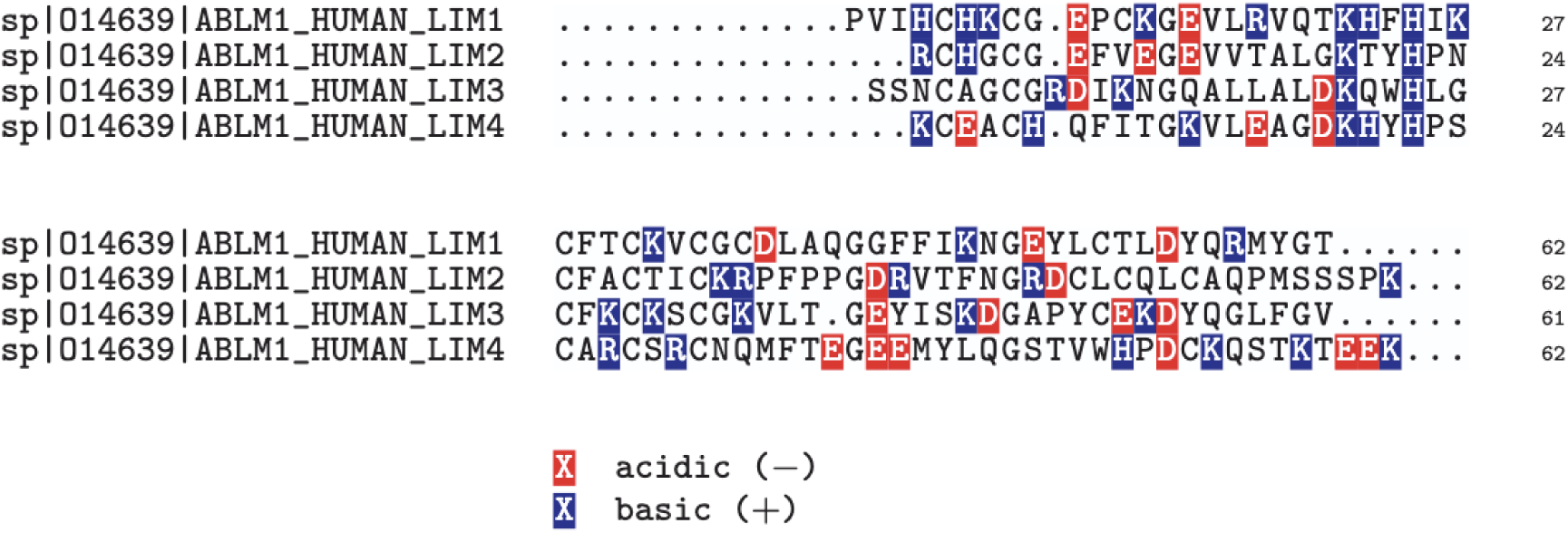
ABLIM LIM domain sequence alignment. Residues are colored according to their functional charge properties.

### S.3 Detailed theory

#### S.3.1 Framework steps

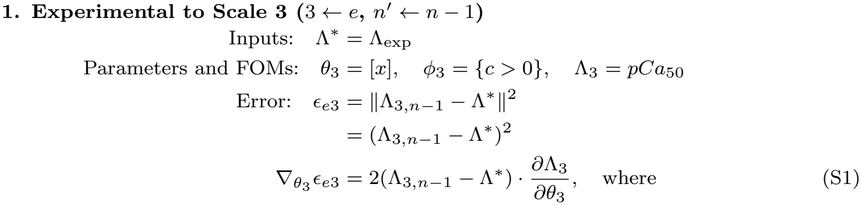

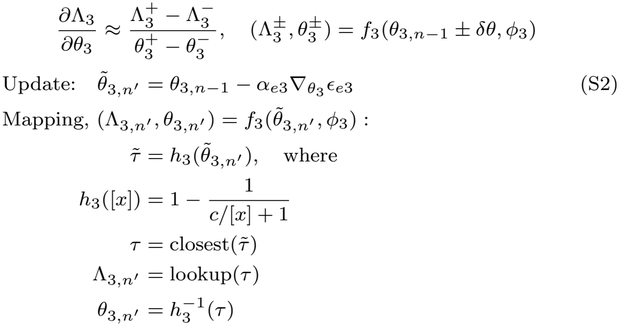

Our implementation uses FOM error evaluations (*ɛ_ij_*) that are normalized by the target value Λ, to ensure comparable weighting across scales. 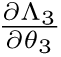 can be computed via central finite difference by calling *f*_3_ twice at *θ*_3*,n*_*_−_*_1_ ± *δθ* (with *δθ* chosen large enough to snap to distinct lookup table entries, 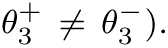 For simplicity, we approximate Eq. S2 with a fixed point iteration (Eq. S3).

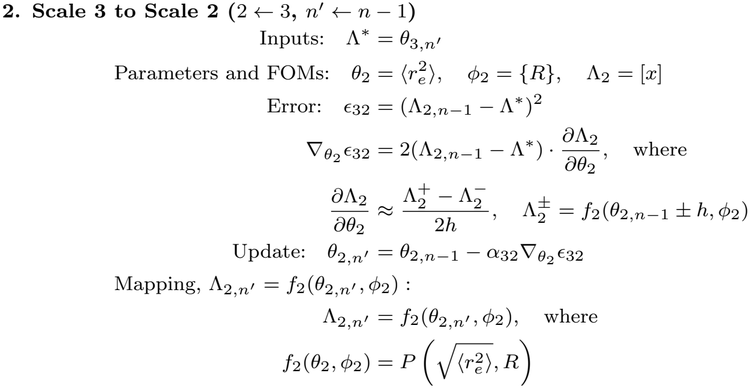

The Flory scaling relation in Eq. 2 is used to relate the *r_rms_*values for the full ABLIM1 IDR and its fragment.

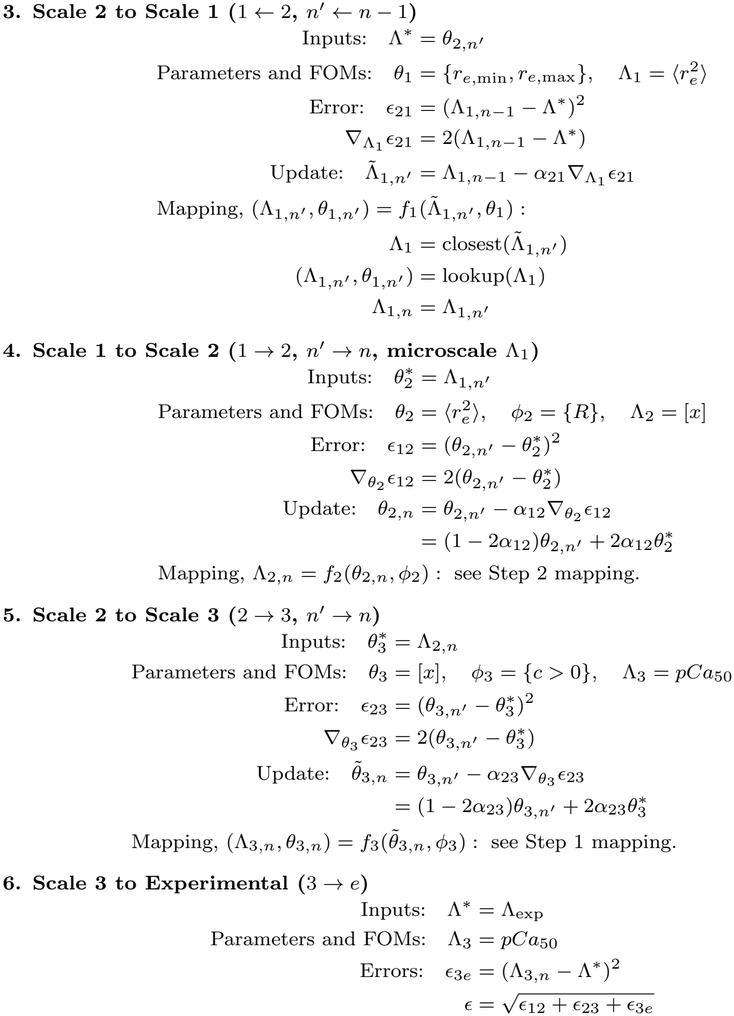

The error subscripts reflect that we assess the L2 error during the upscaling steps.

#### S.3.2 Optimization

In this study, we use a fixed point iteration in lieu of the gradient method described by Eq. S2 to update the parameters at each scale where applicable. This is shown for updating parameter *θ_i_* for scale i, based on receiving a target FOM Λ^∗^

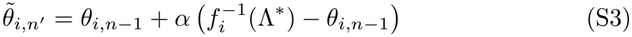

where we control the update stepsize with *α*, a dimensionless dampening constant.

#### S.3.3 Alternative model formulations

We consider a case where we account for GSK3B phosphorylation at the S216 position bridging the LIM2 and LIM3 domains (pext). This is to address the potential scenario where the phosphorylation state of S216 is a key determinant of the GSK3B-dependent ABLIM1/titin z1z2 binding observed in vitro [6]. Here we simply assume that pS216 prevents the LIM domains from binding z1z2, and thus reduces the fraction of the inhibitory ABLIM1 population (*ψ_i_*). To reflect this population shift, we rescale the [LIM] term in Eq. 5 by *ψ_i_*.

In the event that LIM domain binding to the thin filament directly impacts the Ca^2+^ dissociation rate k*_off_*, we define an effective *k*^′^_off_ given by a weighted average of the normal, i.e. slow, (LIM-free TnC) off rate and the fast (LIM-bound TnC) off rate:

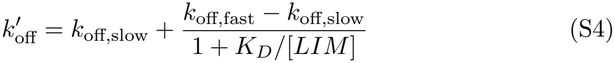

We use this formulation with the koff configuration.

To reflect multivalent LIM domain binding to the target, a property reflected in many LIM-domain containing proteins [91], we adapted the avidity model of Einav *et al* for bivalent ligands coupled with disordered linkers [57]. The bivalent binding mechanism consists of a single ligand binding event to its target site, which in turn localizes the linked binding partner to its respective site. An enhancement of the latter’s binding is possible when the ligand linker length (and orientation) matches the distance between ligand binding sites, which can be modeled as an enhanced binding affinity via

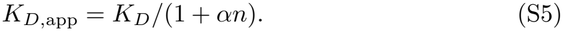

where *K_D,_*_app_ is the enhanced binding affinity and *αn* is an avidity factor. Einav *et al* modeled the *n* term as a Gaussian chain distribution of the form Eq. 3 e.g. 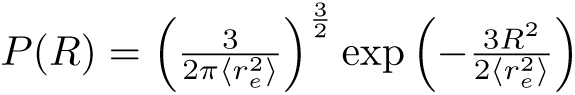 that depends on the bivalent ligand’s bridging linker *r_rms_*. The sequence length of the linker spanning LIM2 and LIM3 is 15 residues, which corresponds to a counter length of 57 Å using the approximation *l_c_* ≈ *b*_0_*l*, with *b*_0_ = 3.8Å typically used for the residue length [92]. Although many short linkers tend to abide worm-like chain statistics [92], in our case *l_c_* ≫ *ξ*, where *ξ* is the persistence length (3.04Å), which places the linker in the Gaussian chain regime. Based on this observation, we use *P* (*R*) for *n* and the constant *α* = 5 × 10^6^ from fits reported for multivalent antibodies to HIV1 [57]. We lastly assume that 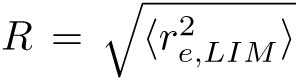 for the distance between target sites, where we use *r_rms_*=3.4 nm for the linker. The Eq. S5 term is therefore used directly in place of the K*_D_* term in Eq. 5 for our inhibited passive tension description.

### S.4 Results

#### S.4.1 Optimization example

In this example, we evaluate Alg. 2, based on defining *τ* for the macroscale by

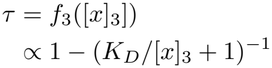

where [*x*]*_i_* is the [LIM] for module *i* and the Hill expression is defined by Eq. 5. Convergence is shown in Fig. S2, where we see that both the macroscale- and mesoscale-derived concentrations rapidly approach steady-state values over successive iterations. The concentration inferred from the macroscale relaxation, *x*_conc_, stabilizes at approximately 5.57 *µ*M, while the concentration inferred from the mesoscale response, *r_e_*, approaches approximately 4.53 *µ*M. Both estimates exhibit rapid initial changes followed by smaller adjustments, indicating stabilization of the iterative procedure. The difference between their final values, however, indicates that the two scales do not converge to an identical concentration. This discrepancy manifests in a significant FOM error, which can be interpreted as a mismatch in the information shared between two coupled modules. Such discrepancies can be used to identify better models or physical descriptions to better establish self-consistency.

**Figure S2:**
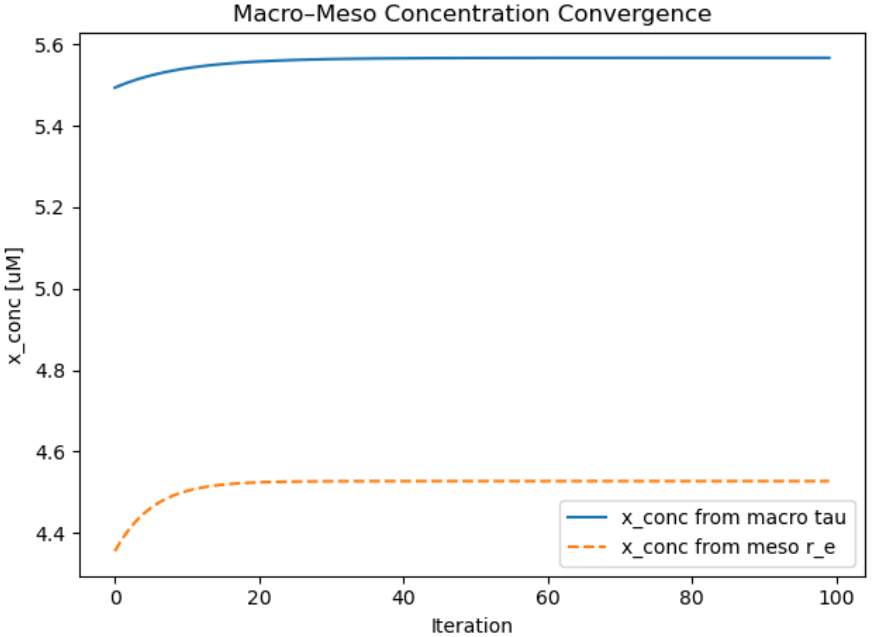
Macro-meso concentration estimates over 100 iterations of the multiscale algorithm. The solid blue curve represents the concentration inferred from the macroscale relaxation (*x*_conc_), while the dashed orange curve represents the concentration inferred from the mesoscale response (*r_e_*). Both estimates approach stable values, with a persistent difference between their respective steady-state concentrations.

## References

[1] Viola Kooij et al. “Identification of cardiac myofilament protein isoforms using multiple mass spectrometry based approaches”. PROTEOMICS - Clinical Applications 8.7-8 (2014), pp. 578–589. issn: 18628346.

[2] Kenneth S. Campbell, Paul M.L. Janssen, and Stuart G. Campbell. “Force-Dependent Recruitment from the Myosin Off State Contributes to Length-Dependent Activation”. Biophysical Journal 115 (3 2018), pp. 543–553. issn: 15420086.

[3] Genaro A Ramirez-Correa et al. “Targeted proteomics of myofilament phosphorylation and other protein posttranslational modifications.” Proteomics. Clinical applications 8 (7-8 2014), pp. 543–53. issn: 1862-8354.

[4] Yan Bing Liu et al. Abnormal phosphorylation / dephosphorylation and Ca2+ dysfunction in heart failure. 2024.

[5] Bin Sun and Peter M. Kekenes-Huskey. “Myofilament-associated proteins with intrinsic disorder (MAPIDs) and their resolution by computational modeling”. Quarterly Reviews of Biophysics 56 (2023).

[6] Marisa J. Stachowski-Doll et al. “GSK-3B Localizes to the Cardiac Z-Disc to Maintain Length Dependent Activation”. Circulation Research 130.6 (2022), pp. 871–886.

[7] Bin Sun et al. “GSK3-driven phosphorylation of ABLIM1 regulates its interactions with titin cardiac muscle”. Journal of General Physiology 157.5 (2025).

[8] D J Roof et al. “Molecular characterization of abLIM, a novel actin-binding and double zinc finger protein.” The Journal of cell biology 138 (3 1997), pp. 575–88. issn: 0021-9525.

[9] Hui Cheng et al. Targeting GSK-3 family members in the heart: A very sharp double-edged sword. 2011.

[10] Jonathan A. Kirk et al. “Cardiac resynchronization sensitizes the sarcomere to calcium by reactivating GSK-3”. Journal of Clinical Investigation 124.1 (2013), p. 129139.

[11] Henk Granzier, Hideto Fukushima, and Charles S. Chung. “Titin-isoform dependence of titin-actin interaction and its regulation by S100A1/ Ca2+ in skinned myocardium”. Journal of Biomedicine and Biotechnology 2010 (2010). issn: 11107243.

[12] Ryan D Mateja, Marion L Greaser, and Pieter P de Tombe. “Impact of titin isoform on length dependent activation and cross-bridge cycling kinetics in rat skeletal muscle”. BBA - Molecular Cell Research 1833 (4 2013), pp. 804–811.

[13] Yasser Aboelkassem et al. “Multiscale models of cardiac muscle biophysics and tissue remodeling in hypertrophic cardiomyopathies”. Current Opinion in Biomedical Engineering 11 (2019), p. 3544.

[14] Pankaj Kumar Chauhan and Ramanathan Sowdhamini. “LIM domain-wide comprehensive virtual mutagenesis provides structural rationale for cardiomyopathy mutations in CSRP3”. Scientific Reports 12.1 (2022).

[15] “A novel mutation in FHL1 in a family with X-linked scapuloperoneal myopathy: phenotypic spectrum and structural study of FHL1 mutations.” Journal of the neurological sciences 296 (1-2 2010), pp. 22–9. issn: 1878-5883.

[16] Rashmi Santhoshkumar et al. “A Dominant C150Y Mutation in FHL1Induces Structural Alterations in LIM2 Domain Causing Protein Aggregation In Human and Drosophila Indirect Flight Muscles”. Journal of Molecular Neuroscience 71.11 (2021), p. 23242335.

[17] Vilmos Zsolnay et al. “Cracked actin filaments as mechanosensitive receptors”. Biophysical Journal 123.19 (2024), p. 32833294.

[18] Zi Hao Liu et al. Biological insights from integrative modeling of intrinsically disordered protein systems. 2025.

[19] Paulo C. T. Souza et al. “Martini 3: a general purpose force field for coarse-grained molecular dynamics”. Nature Methods 18.4 (2021), pp. 382–388. issn: 1548-7105.

[20] Andreas Vitalis and Rohit V. Pappu. “ABSINTH: A new continuum solvation model for simulations of polypeptides in aqueous solutions”. Journal of Computational Chemistry 30.5 (2008), p. 673699.

[21] Zi Hao Liu, et al. “Computational Methods to Investigate Intrinsically Disordered Proteins and their Complexes” (2024).

[22] John Jeremy Rice et al. “Approximate model of cooperative activation and crossbridge cycling in cardiac muscle using ordinary differential equations”. Biophysical Journal 95 (5 2008), pp. 2368–2390. issn: 15420086.

[23] Sander Land et al. “A model of cardiac contraction based on novel measurements of tension development in human cardiomyocytes”. Journal of Molecular and Cellular Cardiology 106 (2017), pp. 68–83. issn: 10958584.

[24] Kenneth S. Campbell. “Dynamic coupling of regulated binding sites and cycling myosin heads in striated muscle”. Journal of General Physiology 143 (3 2014), pp. 387–399. issn: 00221295.

[25] Alexandre Lewalle et al. “Cardiac length-dependent activation driven by force-dependent thick-filament dynamics”. Biophysical Journal 123 (18 2024), pp. 2996–3009. issn: 15420086.

[26] Sarah Kosta et al. “FiberSim: A flexible open-source model of myofilament-level contraction”. Biophysical Journal 121.2 (2022), p. 175182.

[27] Caterina Squarci et al. “Spatial control of myosin regulatory light chain phosphorylation modulates cardiac thick filament mechanosensing”. Proceedings of the National Academy of Sciences 123.6 (2026).

[28] Yanhang Zhang et al. “Multi-scale Modeling of the Cardiovascular System: Disease Development, Progression, and Clinical Intervention”. Annals of Biomedical Engineering 44 (9 2016), pp. 2642–2660. issn: 15739686.

[29] Momcilo Prodanovic et al. “Computational Modeling of Sarcomere Protein Mutations and Drug Effects on Cardiac Muscle Behavior”. BIBE 2021-21st IEEE International Conference on BioInformatics and BioEngineering, Proceedings. Institute of Electrical and Electronics Engineers Inc., 2021. isbn: 9781665442619.

[30] Chang Yoon Doh, et al. “Basic science methods for the characterization of variants of uncertain significance in hypertrophic cardiomyopathy”. Frontiers in Cardiovascular Medicine 10 (2023).

[31] Lane W. Votapka et al. “SEEKR2: Versatile Multiscale Milestoning Utilizing the OpenMM Molecular Dynamics Engine”. Journal of Chemical Information and Modeling 62 (13 2022), pp. 3253–3262. issn: 1549960X.

[32] J.R. Silva et al. “A multiscale model linking ion-channel molecular dy-namics and electrostatics to the cardiac action potential”. Proceedings of the National Academy of Sciences 106.27 (2009), pp. 11102–11106.

[33] Abigail E. Teitgen et al. “Multiscale modeling shows how 2-deoxy-ATP rescues ventricular function in heart failure”. Proceedings of the National Academy of Sciences 121.35 (2024).

[34] Kenneth S. Campbell. “Compliance Accelerates Relaxation in Muscle by Allowing Myosin Heads to Move Relative to Actin”. Biophysical Journal 110.3 (2016), p. 661668.

[35] Mark Abraham et al. GROMACS 2024.3 Manual. 2024.

[36] Huang J. “CHARMM36m: an improved force field for folded and intrinsically disordered proteins”. Nat Methods 14.1 (2017), pp. 71–73.

[37] Daniel R. Roe and III Cheatham Thomas E. “PTRAJ and CPPTRAJ: Software for Processing and Analysis of Molecular Dynamics Trajectory Data”. Journal of Chemical Theory and Computation 9.7 (2013), pp. 3084– 3095.

[38] Jhullian J. Alston et al. “The Analytical Flory Random Coil Is a Simple-to-Use Reference Model for Unfolded and Disordered Proteins”. Journal of Physical Chemistry B 127.21 (2023), pp. 4746–4760. issn: 15205207.

[39] Lara Clemens et al. “Determination of the molecular reach of the protein tyrosine phosphatase SHP-1”. Biophysical Journal 120 (10 2021), pp. 2054–2066. issn: 15420086.

[40] Jalal K. Siddiqui et al. “Myofilament Calcium Sensitivity: Consequences of the effective concentration of troponin I”. Frontiers in Physiology 7 (DEC 2016), p. 632. issn: 1664042X.

[41] Jianmin Meng et al. “High-resolution crystal structures of villin headpiece and mutants with reduced F-actin binding activity”. Biochemistry 44 (36 2005), pp. 11963–11973. issn: 00062960.

[42] Cheri M. Hampton et al. “The 3D Structure of Villin as an Unusual F-Actin Crosslinker”. Structure 16 (12 2008), pp. 1882–1891. issn: 09692126.

[43] Garth R. Brown et al. “Gene: a gene-centered information resource at NCBI”. Nucleic Acids Research 43.D1 (2014), p. D36D42.

[44] Tilman Flock et al. Controlling entropy to tune the functions of intrinsically disordered regions. 2014.

[45] Jennifer L Stamos et al. “Structural basis of GSK-3 inhibition by N-terminal phosphorylation and by the Wnt receptor LRP6”. eLife 3 (2014).

[46] Martina Krüger and Wolfgang A. Linke. *Titin-based mechanical signalling in normal and failing myocardium*. 2009.

[47] Eric H. Lee et al. “Mechanical strength of the titin Z1Z2-telethonin complex”. Structure 14 (3 2006), pp. 497–509. issn: 09692126.

[48] Nikos Pinotsis et al. “Evidence for a dimeric assembly of two titin/telethonin complexes induced by the telethonin C-terminus”. Journal of Structural Biology 155.2 (2006), p. 239250.

[49] Samuel Genheden et al. “Starting-Condition Dependence of Order Parameters Derived from Molecular Dynamics Simulations”. Journal of Chemical Theory and Computation 6.7 (2010), pp. 2176–2190.

[50] Ralph Knöll, et al. “The cardiac mechanical stretch sensor machinery involves a Z disc complex that is defective in a subset of human dilated cardiomyopathy.” Cell 111 (7 2002), pp. 943–55. issn: 0092-8674.

[51] Ralph Knöll, et al. “Telethonin Deficiency Is Associated With Maladaptation to Biomechanical Stress in the Mammalian Heart”. Circulation Research 109 (7 2011), pp. 758–769. issn: 0009-7330.

[52] A.F. Huxley. “Muscle Structure and Theories of Contraction”. Progress in Biophysics and Biophysical Chemistry 7 (1957), p. 255318.

[53] Nusrat Sadia Khan, Timothy King, and Amanda Randles. “Learning Representative Physiological States for Efficient Coronary Hemodynamic Digital Twins”. AI Summit 26 (2026), p. 15.

[54] Francesco Regazzoni, Luca Dedè, and Alfio Quarteroni. “Biophysically detailed mathematical models of multiscale cardiac active mechanics”. PLoS Computational Biology 16 (10 2020). issn: 15537358.

[55] Gernot Plank et al. “From mitochondrial ion channels to arrhythmias in the heart: computational techniques to bridge the spatio-temporal scales”. *Philosophical Transactions of the Royal Society A: Mathematical*, Physical and Engineering Sciences 366.1879 (2008), p. 33813409.

[56] Saiti S Halder, et al. “Mechanisms of pathogenicity in the hypertrophic cardiomyopathy-associated TPM1 variant S215L”. PNAS Nexus 2.3 (2023). Ed. by Josh Wand.

[57] Tal Einav et al. “Harnessing Avidity: Quantifying the Entropic and Energetic Effects of Linker Length and Rigidity for Multivalent Binding of Antibodies to HIV-1”. Cell Systems 9 (5 2019), 466–474.e7. issn: 24054720.

[58] Vijay Rao et al. “PKA Phosphorylation of Cardiac Troponin I Modulates Activation andRelaxation Kinetics of Ventricular Myofibrils”. Biophysical Journal 107.5 (2014), p. 11961204.

[59] Juan Eiros Zamora et al. “Troponin structure: its modulation by Ca 2+ and phosphorylation studied by molecular dynamics simulations”. Physical Chemistry Chemical Physics 18.30 (2016), pp. 20691–20707. issn: 1463-9076.

[60] Andrea E. Deranek et al. “Structure and Dynamics of the Flexible Cardiac Troponin T Linker Domain in a Fully Reconstituted Thin Filament”. Biochemistry 61.13 (2022), p. 12291242.

[61] Michelle Rodriguez Garcia et al. “Disruption of Z-Disc Function Promotes Mechanical Dysfunction in Human Myocardium: Evidence for a Dual Myofilament Modulatory Role by Alpha-Actinin 2.” International journal of molecular sciences 24 (19 2023). issn: 1422-0067.

[62] Helene Tigro et al. “In silico conformational dynamics of the-actinin-2 actin-binding domain upon phosphorylation”. Biophysical Journal 125.16 (2026), p. 42704287.

[63] Brett A. Colson et al. “Site-directed spectroscopy of cardiac myosin-binding protein C reveals effects of phosphorylation on protein structural dynamics”. Proceedings of the National Academy of Sciences 113.12 (2016), p. 32333238.

[64] Sen Yang et al. “Self-construction of actin networks through phase separationinduced abLIM1 condensates”. Proceedings of the National Academy of Sciences 119.29 (2022).

[65] Lyudmyla Dorosh, Holger Wille, and Maria Stepanova. “Multiscale simulations of folded and intrinsically disordered region-containing protein condensates”. Biophysical Journal 125.2 (2026), p. 594615.

[66] F. Emil Thomasen et al. “Improving Martini 3 for Disordered and Multidomain Proteins”. Journal of Chemical Theory and Computation 18 (4 2022), pp. 2033–2041. issn: 15499626.

[67] Hagen Hofmann et al. “Polymer scaling laws of unfolded and intrinsically disordered proteins quantified with single-molecule spectroscopy”. BIOPHYSICS AND COMPUTATIONAL BIOLOGY 109.40 (2012), pp. 16155–16160.

[68] Alex S. Holehouse et al. “CIDER: Resources to Analyze Sequence-Ensemble Relationships of Intrinsically Disordered Proteins”. Biophysical Journal 112.1 (2017), p. 1621.

[69] Giulio Tesei et al. “Conformational ensembles of the human intrinsically disordered proteome”. Nature 626 (8000 2024), pp. 897–904. issn: 14764687.

[70] Kari Gaalswyk, Austin Haider, and Kingshuk Ghosh. “Critical Assessment of Self-Consistency Checks in the All-Atom Molecular Dynamics Simulation of Intrinsically Disordered Proteins”. Journal of Chemical Theory and Computation 19 (10 2023), pp. 2973–2984. issn: 15499626.

[71] Massimiliano Bonomi et al. “Principles of protein structural ensemble determination”. Current Opinion in Structural Biology 42 (2017), p. 106116.

[72] David Van Valen, Mikko Haataja, and Rob Phillips. “Biochemistry on a Leash: The Roles of Tether Length and Geometry in Signal Integration Proteins”. Biophysical Journal 96 (4 2009), pp. 1275–1292.

[73] Joo M. C. Teixeira et al. “IDPConformerGenerator: A Flexible Software Suite for Sampling the Conformational Space of Disordered Protein States”. The Journal of Physical Chemistry A 126.35 (2022), p. 59856003.

[74] Brenda Russell and Christopher Soĺıs. “Mechanosignaling pathways alter muscle structure and function by post-translational modification of existing sarcomeric proteins to optimize energy usage”. Journal of Muscle Research and Cell Motility 42 (2 2021), pp. 367–380. issn: 0142-4319.

[75] Akinori Kimura. “Molecular basis of hereditary cardiomyopathy: abnormalities in calcium sensitivity, stretch response, stress response and beyond”. Journal of Human Genetics 55 (2 2010), pp. 81–90.

[76] Huan-Xiang Zhou, Germán Rivas, and Allen P Minton. “Macromolecular Crowding and Confinement: Biochemical, Biophysical, and Potential Physiological Consequences *”. Annual Review of Biophysics 37 (1 2008), pp. 375–397.

[77] Maria V. Razumova, Anna E. Bukatina, and Kenneth B. Campbell. “Stiffness-distortion sarcomere model for muscle simulation”. Journal of Applied Physiology 87.5 (1999), p. 18611876.

[78] Wolfgang F. Bluhm et al. “Mechanisms of length history-dependent tension in an ionic model of the cardiac myocyte”. American Journal of Physiology-Heart and Circulatory Physiology 274.3 (1998), H1032H1040.

[79] John Jeremy Rice and Pieter P. de Tombe. “Approaches to modeling cross-bridges and calcium-dependent activation in cardiac muscle”. Progress in Biophysics and Molecular Biology 85 (2-3 2004), pp. 179–195. issn: 00796107.

[80] Edward Pate and Roger Cooke. “A model for the interaction of muscle cross-bridges with ligands which compete with ATP”. Journal of Theoretical Biology 118.2 (1986), p. 215230.

[81] Fisal Asiri et al. “Mathematical modeling of active contraction of the human cardiac myocyte: A review.” Heliyon 9 (9 2023), e20065. issn: 2405-8440.

[82] Bertrand C W Tanner, Thomas L Daniel, and Michael Regnier. “Sarcomere lattice geometry influences cooperative myosin binding in muscle”. PLoS Computational Biology 3 (7 2007), pp. 1195–1211.

[83] Edward P Manning, Jil C Tardiff, and Steven D Schwartz. “A Model of Calcium Activation of the Cardiac Thin Filament”. Biochemistry 50 (34 2011), pp. 7405–7413.

[84] Cristina M. Risi et al. “Cryo-Electron Microscopy Reveals Cardiac Myosin Binding Protein-C M-Domain Interactions with the Thin Filament”. Journal of Molecular Biology 434.24 (2022), p. 167879.

[85] Myongin Oh et al. “Automated collective variable discovery forMFSD2A transporter from molecular dynamicssimulations”. Biophysical Journal 123.17 (2024), p. 29342955.

[86] Melissa J. Landrum et al. “ClinVar: public archive of relationships among sequence variation and human phenotype”. Nucleic Acids Research 42.D1 (2013), p. D980D985.

[87] Patricia J. Sullivan et al. “SpliceVarDB: A comprehensive database of experimentally validated human splicing variants”. The American Journal of Human Genetics 111.10 (2024), p. 21642175.

[88] Peter V. Hornbeck et al. “PhosphoSitePlus, 2014: mutations, PTMs and recalibrations”. Nucleic Acids Research 43.D1 (2014), p. D512D520.

[89] Pedro Romero et al. “Sequence complexity of disordered protein”. *Proteins: Structure*, Function, and Genetics 42.1 (2000), p. 3848.

[90] Thomas Irving et al. “Thick-filament strain and interfilament spacing in passive muscle: Effect of titin-based passive tension”. Biophysical Journal 100 (6 2011), pp. 1499–1508. issn: 15420086.

[91] Xiaoyu Sun et al. “Mechanosensing through Direct Binding of Tensed F-Actin by LIM Domains”. Developmental Cell 55.4 (2020), 468482.e7.

[92] Huan Xiang Zhou. Polymer Models of Protein Stability, Folding, and Interactions. 2004.

