## Supplementary material for "MIMOSA: Bi-directional multiscale modeling toward resolving ABLIM1-dependent regulation of sarcomere force": Full Supplement

### S Supplement

#### S.1 Tables

| Parameter | Value | Description |
| --- | --- | --- |
| **Flory / Microscale & Mesoscale** | | |
| Actin/actin separation, $R$ | 30.4 [nm] [90] | Thin filament spacing |
| $N_{343-473}$ ($N_{short}$) | 131 | MD fragment length (aa) |
| $N_{343-710}$ ($N_{full}$) | 368 | Full-length IDR length (aa) |
| $r_{rms}$ (RE_MICRO), SS (343–473) | 17.9 [nm] Fig. 3a) | Unphosphorylated fragment RMS end-to-end distance |
| Exponent, $\nu$, SS (343–473) | 0.68 | Unphosphorylated Flory scaling exponent |
| $r_{rms}$ (RE_MICRO), DD (343–473) | 13.3 [nm] Fig. 3a) | Phosphomimic fragment RMS end-to-end distance |
| Exponent, $\nu$, DD (343–473) | 0.65 | Phosphomimic Flory scaling exponent |
| $r_{rms}$ (RE_MESO), SS (343–710) | 36.0 [nm] | Extrapolated full-length SS end-to-end distance |
| $r_{rms}$ (RE_MESO), DD (343–710) | 26.1 [nm] | Extrapolated full-length DD end-to-end distance |
| **Matmyosim (Macroscale)** | | |
| DD, $L_0$ | 984 [nm] | Resting slack length (WT/phosphorylated) |
| DD, $k_p$ ($\mathrm{k}_p$) | 118 [N $\mathrm{m}^{-2}\mathrm{nm}^{-1}$] | Max passive tension constant ($\tau_{macro} \equiv 1.0$) |
| SS, $L_0$ | 912 [nm] | Resting slack length (GSK3B KO/unphosphorylated) |
| SS, $k_p$ ($\mathrm{k}_p$) | 14 [N $\mathrm{m}^{-2}\mathrm{nm}^{-1}$] | Inhibited passive tension constant ($\tau_{macro} = 0.12$) |
| **MIMOSA configurations** | | |
| Hill coefficient, $n$ (`nHill`) | 2 (BASE) | LIM-titin binding cooperativity |
| LIM binding affinity, $K_D$ | 1 [$\mu$M] (BASE) | Dissociation constant for LIM-titin z1z2 |
| Avidity factor, $\alpha$ | $5 \times 10^6$ (AVIDITY) | Bivalent binding enhancement constant [57] |
| LIM2–LIM3 linker contour length, $l_c$ | 5.7 [nm](AVIDITY) | 15-aa linker contour length ($b_0 = 3.8$ Å) |
| LIM2–LIM3 linker $r_{rms}$ | 3.4 [nm] (AVIDITY) | Bridging linker RMS end-to-end distance |

Table S1: **Representative model and experimental parameters**. Flory parameters are used with Eq. 2, while the **Matmyosim** parameters are used as described in Methods. Parameters are derived from Sun et al [7] unless otherwise cited. Other model parameters are included with input configuration files provided with the code distribution.

| Sequence | +D | $f_p$ | $f_n$ | $\|f_p - f_n\|$ | Description |
|---|---|---|---|---|---|
| RMIHRSTSQGSIN | 0 | 0.15 | 0 | 0.15 | extended |
| RMIHR**D**T**D**QGSIN | ++ | 0.15 | 0.15 | 0 | baseline |

Table S2: R445-N457 Sequence within LIM4-villin linker. Partial charges on fragments from [7].

#### S.2 Figures

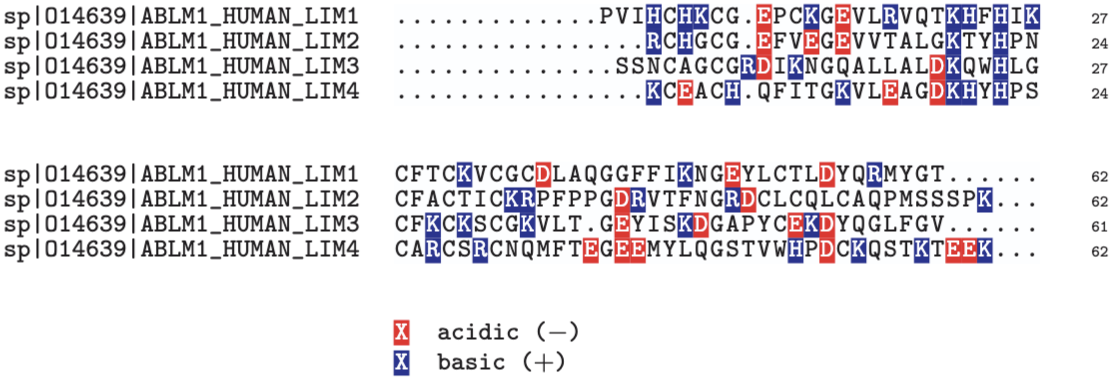



Figure S1: **ABLIM LIM domain sequence alignment.** Residues are colored according to their functional charge properties..

### S.3 Detailed theory

#### S.3.1 Framework steps

**1. Experimental to Scale 3 (**$3 \leftarrow e$**,** $n' \leftarrow n-1$**)**

$$
\begin{aligned}
\text{Inputs:}\quad \Lambda^* &= \Lambda_{\text{exp}} \\
\text{Parameters and FOMs:}\quad \theta_3 &= [x], \quad \phi_3 = \{c > 0\}, \quad \Lambda_3 = pCa_{50} \\
\text{Error:}\quad \epsilon_{e3} &= \|\Lambda_{3,n-1} - \Lambda^*\|^2 \\
&= (\Lambda_{3,n-1} - \Lambda^*)^2
\end{aligned}
$$

$$
\nabla_{\theta_3}\epsilon_{e3} = 2(\Lambda_{3,n-1} - \Lambda^*) \cdot \frac{\partial \Lambda_3}{\partial \theta_3}, \quad \text{where} \tag{S1}
$$

$$
\frac{\partial \Lambda_3}{\partial \theta_3} \approx \frac{\Lambda_3^+ - \Lambda_3^-}{\theta_3^+ - \theta_3^-}, \quad (\Lambda_3^\pm, \theta_3^\pm) = f_3(\theta_{3,n-1} \pm \delta\theta, \phi_3)
$$

$$
\text{Update:}\quad \tilde{\theta}_{3,n'} = \theta_{3,n-1} - \alpha_{e3}\nabla_{\theta_3}\epsilon_{e3} \tag{S2}
$$

$$
\begin{aligned}
\text{Mapping, } (\Lambda_{3,n'}, \theta_{3,n'}) &= f_3(\tilde{\theta}_{3,n'}, \phi_3): \\
\tilde{\tau} &= h_3(\tilde{\theta}_{3,n'}), \quad \text{where} \\
h_3([x]) &= 1 - \frac{1}{c/[x] + 1} \\
\tau &= \text{closest}(\tilde{\tau}) \\
\Lambda_{3,n'} &= \text{lookup}(\tau) \\
\theta_{3,n'} &= h_3^{-1}(\tau)
\end{aligned}
$$

Our implementation uses FOM error evaluations ($\epsilon_{ij}$) that are normalized by the target value $\Lambda$, to ensure comparable weighting across scales. $\frac{\partial \Lambda_3}{\partial \theta_3}$ can be computed via central finite difference by calling $f_3$ twice at $\theta_{3,n-1} \pm \delta\theta$ (with $\delta\theta$ chosen large enough to snap to distinct lookup table entries, $\theta_3^+ \neq \theta_3^-$). For simplicity, we approximate Eq. S2 with a fixed point iteration (Eq. S3).

**2. Scale 3 to Scale 2 (**$2 \leftarrow 3$**,** $n' \leftarrow n-1$**)**

$$
\begin{aligned}
\text{Inputs:}\quad \Lambda^* &= \theta_{3,n'} \\
\text{Parameters and FOMs:}\quad \theta_2 &= \langle r_e^2 \rangle, \quad \phi_2 = \{R\}, \quad \Lambda_2 = [x] \\
\text{Error:}\quad \epsilon_{32} &= (\Lambda_{2,n-1} - \Lambda^*)^2 \\
\nabla_{\theta_2}\epsilon_{32} &= 2(\Lambda_{2,n-1} - \Lambda^*) \cdot \frac{\partial \Lambda_2}{\partial \theta_2}, \quad \text{where} \\
\frac{\partial \Lambda_2}{\partial \theta_2} &\approx \frac{\Lambda_2^+ - \Lambda_2^-}{2h}, \quad \Lambda_2^\pm = f_2(\theta_{2,n-1} \pm h, \phi_2) \\
\text{Update:}\quad \theta_{2,n'} &= \theta_{2,n-1} - \alpha_{32}\nabla_{\theta_2}\epsilon_{32} \\
\text{Mapping, } \Lambda_{2,n'} = f_2(\theta_{2,n'}, \phi_2): & \\
\Lambda_{2,n'} &= f_2(\theta_{2,n'}, \phi_2), \quad \text{where} \\
f_2(\theta_2, \phi_2) &= P\left(\sqrt{\langle r_e^2 \rangle}, R\right)
\end{aligned}
$$

The Flory scaling relation in Eq. 2 is used to relate the $r_{rms}$ values for the full ABLIM1 IDR and its fragment.

**3. Scale 2 to Scale 1 ($1 \leftarrow 2$, $n' \leftarrow n-1$)**

$$
\begin{aligned}
\text{Inputs:}\quad \Lambda^* &= \theta_{2,n'} \\
\text{Parameters and FOMs:}\quad \theta_1 &= \{r_{e,\min}, r_{e,\max}\}, \quad \Lambda_1 = \langle r_e^2 \rangle \\
\text{Error:}\quad \epsilon_{21} &= (\Lambda_{1,n-1} - \Lambda^*)^2 \\
\nabla_{\Lambda_1} \epsilon_{21} &= 2(\Lambda_{1,n-1} - \Lambda^*) \\
\text{Update:}\quad \tilde{\Lambda}_{1,n'} &= \Lambda_{1,n-1} - \alpha_{21} \nabla_{\Lambda_1} \epsilon_{21} \\
\text{Mapping, } (\Lambda_{1,n'}, \theta_{1,n'}) &= f_1(\tilde{\Lambda}_{1,n'}, \theta_1): \\
\Lambda_1 &= \text{closest}(\tilde{\Lambda}_{1,n'}) \\
(\Lambda_{1,n'}, \theta_{1,n'}) &= \text{lookup}(\Lambda_1) \\
\Lambda_{1,n} &= \Lambda_{1,n'}
\end{aligned}
$$

**4. Scale 1 to Scale 2 ($1 \rightarrow 2$, $n' \rightarrow n$, microscale $\Lambda_1$)**

$$
\begin{aligned}
\text{Inputs:}\quad \theta_2^* &= \Lambda_{1,n'} \\
\text{Parameters and FOMs:}\quad \theta_2 &= \langle r_e^2 \rangle, \quad \phi_2 = \{R\}, \quad \Lambda_2 = [x] \\
\text{Error:}\quad \epsilon_{12} &= (\theta_{2,n'} - \theta_2^*)^2 \\
\nabla_{\theta_2} \epsilon_{12} &= 2(\theta_{2,n'} - \theta_2^*) \\
\text{Update:}\quad \theta_{2,n} &= \theta_{2,n'} - \alpha_{12} \nabla_{\theta_2} \epsilon_{12} \\
&= (1 - 2\alpha_{12})\theta_{2,n'} + 2\alpha_{12}\theta_2^* \\
\text{Mapping, } \Lambda_{2,n} &= f_2(\theta_{2,n}, \phi_2): \text{ see Step 2 mapping.}
\end{aligned}
$$

**5. Scale 2 to Scale 3 ($2 \rightarrow 3$, $n' \rightarrow n$)**

$$
\begin{aligned}
\text{Inputs:}\quad \theta_3^* &= \Lambda_{2,n} \\
\text{Parameters and FOMs:}\quad \theta_3 &= [x], \quad \phi_3 = \{c > 0\}, \quad \Lambda_3 = pCa_{50} \\
\text{Error:}\quad \epsilon_{23} &= (\theta_{3,n'} - \theta_3^*)^2 \\
\nabla_{\theta_3} \epsilon_{23} &= 2(\theta_{3,n'} - \theta_3^*) \\
\text{Update:}\quad \tilde{\theta}_{3,n} &= \theta_{3,n'} - \alpha_{23} \nabla_{\theta_3} \epsilon_{23} \\
&= (1 - 2\alpha_{23})\theta_{3,n'} + 2\alpha_{23}\theta_3^* \\
\text{Mapping, } (\Lambda_{3,n}, \theta_{3,n}) &= f_3(\tilde{\theta}_{3,n}, \phi_3): \text{ see Step 1 mapping.}
\end{aligned}
$$

**6. Scale 3 to Experimental ($3 \rightarrow e$)**

$$
\begin{aligned}
\text{Inputs:}\quad \Lambda^* &= \Lambda_{\text{exp}} \\
\text{Parameters and FOMs:}\quad \Lambda_3 &= pCa_{50} \\
\text{Errors:}\quad \epsilon_{3e} &= (\Lambda_{3,n} - \Lambda^*)^2 \\
\epsilon &= \sqrt{\epsilon_{12} + \epsilon_{23} + \epsilon_{3e}}
\end{aligned}
$$

The error subscripts reflect that we assess the L2 error during the upscaling steps.

##### S.3.2 Optimization

In this study, we use a fixed point iteration in lieu of the gradient method described by Eq. S2 to update the parameters at each scale where applicable. This is shown for updating parameter $\theta_i$ for scale i, based on receiving a target FOM $\Lambda^*$

$$
\tilde{\theta}_{i,n'} = \theta_{i,n-1} + \alpha \left( f_i^{-1}(\Lambda^*) - \theta_{i,n-1} \right) \tag{S3}
$$

where we control the update stepsize with $\alpha$, a dimensionless dampening constant.

##### S.3.3 Alternative model formulations

We consider a case where we account for GSK3B phosphorylation at the S216 position bridging the LIM2 and LIM3 domains (PEXT). This is to address the potential scenario where the phosphorylation state of S216 is a key determinant of the GSK3B-dependent ABLIM1/titin z1z2 binding observed in vitro [6]. Here we simply assume that pS216 prevents the LIM domains from binding z1z2, and thus reduces the fraction of the inhibitory ABLIM1 population ($\psi_i$). To reflect this population shift, we rescale the [LIM] term in Eq. 5 by $\psi_i$.

In the event that LIM domain binding to the thin filament directly impacts the $\mathrm{Ca}^{2+}$ dissociation rate $\mathrm{k}_{off}$, we define an effective $k'_{\text{off}}$ given by a weighted average of the normal, i.e. slow, (LIM-free TnC) off rate and the fast (LIM-bound TnC) off rate:

$$k'_{\text{off}} = k_{\text{off,slow}} + \frac{k_{\text{off,fast}} - k_{\text{off,slow}}}{1 + K_D/[LIM]} \tag{S4}$$

We use this formulation with the KOFF configuration.

To reflect multivalent LIM domain binding to the target, a property reflected in many LIM-domain containing proteins [91], we adapted the avidity model of Einav *et al*for bivalent ligands coupled with disordered linkers [57]. The bivalent binding mechanism consists of a single ligand binding event to its target site, which in turn localizes the linked binding partner to its respective site. An enhancement of the latter's binding is possible when the ligand linker length (and orientation) matches the distance between ligand binding sites, which can be modeled as an enhanced binding affinity via

$$K_{D,\text{app}} = K_D/(1 + \alpha n). \tag{S5}$$

where $K_{D,\text{app}}$ is the enhanced binding affinity and $\alpha n$ is an avidity factor. Einav *et al*modeled the $n$ term as a Gaussian chain distribution of the form Eq. 3 e.g. $P(R) = \left(\frac{3}{2\pi\langle r_e^2\rangle}\right)^{\frac{3}{2}} \exp\left(-\frac{3R^2}{2\langle r_e^2\rangle}\right)$ that depends on the bivalent ligand's bridging linker $r_{rms}$. The sequence length of the linker spanning LIM2 and LIM3 is 15 residues, which corresponds to a counter length of 57 $\mathring{A}$ using the approximation $l_c \approx b_0 l$, with $b_0 = 3.8\mathring{A}$ typically used for the residue length [92]. Although many short linkers tend to abide worm-like chain statistics [92], in our case $l_c \gg \xi$, where $\xi$ is the persistence length ($3.04\mathring{A}$), which places the linker in the Gaussian chain regime. Based on this observation, we use $P(R)$ for $n$ and the constant $\alpha = 5 \times 10^6$ from fits reported for multivalent antibodies to HIV1 [57]. We lastly assume that $R = \sqrt{\langle r_{e,LIM}^2\rangle}$ for the distance between target sites, where we use $r_{rms}$=3.4 nm for the linker. The Eq. S5 term is therefore used directly in place of the $\mathrm{K}_D$ term in Eq. 5 for our inhibited passive tension description.

#### S.4 Results

##### S.4.1 Optimization example

In this example, we evaluate Alg. 2, based on defining $\tau$ for the macroscale by

$$\begin{aligned} \tau &= f_3([x]_3]) \\ &\propto 1 - (K_D/[x]_3 + 1)^{-1} \end{aligned}$$

, where $[x]_i$ is the [LIM] for module $i$ and the Hill expression is defined by Eq. 5. Convergence is shown in Fig. S2, where we see that both the macroscale- and mesoscale-derived concentrations rapidly approach steady-state values over successive iterations. The concentration inferred from the macroscale relaxation, $x_{\text{conc}}$, stabilizes at approximately 5.57 $\mu$M, while the concentration inferred from the mesoscale response, $r_e$, approaches approximately 4.53 $\mu$M. Both estimates exhibit rapid initial changes followed by smaller adjustments, indicating stabilization of the iterative procedure. The difference between their final values, however, indicates that the two scales do not converge to an identical concentration. This discrepancy manifests in a significant FOM error, which can be interpreted as a mismatch in the information shared between two coupled modules. Such discrepancies can be used to identify better models or physical descriptions to better establish self-consistency.

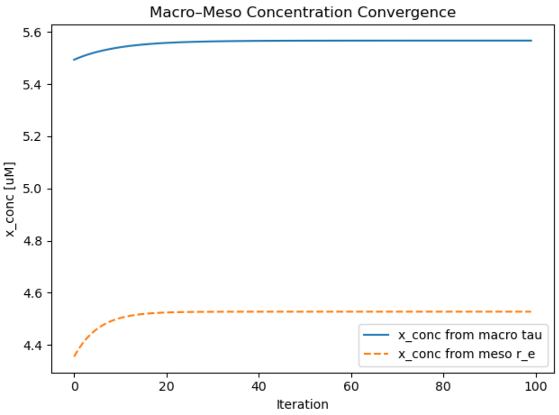


Figure S2: Macro-meso concentration estimates over 100 iterations of the multiscale algorithm. The solid blue curve represents the concentration inferred from the macroscale relaxation ($x_{\text{conc}}$), while the dashed orange curve represents the concentration inferred from the mesoscale response ($r_e$). Both estimates approach stable values, with a persistent difference between their respective steady-state concentrations. .
